# Targeted IL-10 mRNA Therapeutics for the Treatment of Glomerular Inflammatory Diseases

**DOI:** 10.64898/2026.12.14.773276

**Authors:** Alexander H. van Asbeck, Flavien Bizot, Remei Escudero, Lucas Huijs, Jenny van Asbeck-van der Wijst, Johan van der Vlag, Roland Brock, Jürgen Dieker

## Abstract

Inflammatory kidney diseases are a major health burden, and current therapies suffer from dose-limiting systemic side effects. RNA-based therapeutics provide the means to specifically interfere with disease-causing mechanisms, however, to this point their application to kidney diseases has been hampered by the lack of effective targeting strategies. For messenger RNA (mRNA), the challenge is aggravated by the high liver propensity of currently used lipid nanoparticle (LNP) formulations. Here, we demonstrate that peptide-mediated renal targeting of mRNA encoding an immunoregulatory cytokine can attenuate glomerular inflammation and improve disease outcomes. A 15-amino acid peptide derived from human lactoferrin (hLF) was coupled to low-liver propensity LNPs via click chemistry. As shown through confocal microscopy and peptide pull-down assays, the hLF peptide specifically binds to intelectin-1 which is expressed on glomerular endothelial cells in an inflammation-dependent manner. Systemic injection of the targeted IL-10 mRNA LNPs into mice with either an inducible anti-glomerular basement membrane (anti-GBM) nephritis or lipopolysaccharide-induced glomerular inflammation improved a range of kidney function markers including albuminuria, serum creatinine, and blood urea nitrogen levels. Overall, the findings create a strong foundation for capitalizing on the anti-inflammatory capacity of IL-10 through targeted glomerular mRNA delivery and provide a perspective for further development of targeted (m)RNA therapies both to the kidney and other organs.

## 1. Introduction

Inflammatory kidney diseases affect ∼10% of the global population [1,2] and are frequently characterized by pathological signaling within the glomerulus, the specialized filtration interface composed of endothelial cells, podocytes, and mesangial cells. Glomerular injury arises across a broad range of pathologies, including diabetes mellitus, acute kidney injury (AK), hypertension, infection, and autoimmune disease. Despite this diversity of origins, disease progression is driven by conserved molecular pathways involving local production of pro-inflammatory cytokines, activation of resident glomerular cells, and recruitment of circulating leukocytes. Sustained inflammatory signaling not only amplifies immune cell infiltration but also directly induces endothelial cell dysfunction and podocyte injury, leading to cytoskeletal remodeling, loss of barrier integrity, and progressive disruption of glomerular filtration function [3–5]. Persistent inflammation ultimately results in structural damage, maladaptive tissue remodeling, and progressive loss of renal function [6]. Current therapeutic strategies primarily rely on systemic immunosuppression to dampen immune activation; however, they often fail to adequately address pathological signaling within resident glomerular cells and therefore have limited capacity to restore tissue homeostasis or promote tissue repair. Despite the central role of these processes in the progression of immune-mediated and proteinuric renal disorders, no clinically validated strategy exists to selectively modulate inflammatory pathways within glomerular cell populations.

Interleukin-10 (IL-10) is a potent immunoregulatory cytokine that plays a central role in limiting excessive inflammatory responses and maintaining tissue homeostasis. In the kidney, IL-10 suppresses the production of pro-inflammatory cytokines, inhibits antigen-presenting cell activation, and promotes the resolution of immune-mediated tissue injury [7]. Reduced IL-10 activity has been associated with the progression of several glomerular diseases, including glomerulonephritis and lupus nephritis, where persistent inflammation contributes to renal damage and loss of function [7]. Despite its therapeutic potential, the clinical application of recombinant IL-10 has been hampered by its short half-life, side effects of systemic exposure, and limited accumulation at sites of disease [8].

Oligonucleotide-based therapeutics, comprising antisense oligonucleotides (ASOs), siRNA, and mRNA, offer highly specific control over gene expression and represent a promising strategy to address the disease-driving mechanisms in CKD [9–11]. For immune-modulation, mRNA is a highly interesting therapeutic modality as it enables transient expression of therapeutic proteins over a period of 2 – 3 days [12,13].

However, the actual translation of oligonucleotide-based drugs to kidney disease has been constrained by the lack of efficient, cell type-specific delivery systems. Whereas multiple classes of oligonucleotides have been shown to enter proximal tubular epithelial cells, mostly through scavenger receptor–mediated uptake [14–19], delivery mechanisms for glomerular endothelial cells, podocytes, and mesangial cells have remained largely unexplored. Previous efforts to target the glomerulus have primarily relied on nanoparticle size and charge-mediated deposition, antibody-based carriers, or synthetic nanomaterials, achieving proof-of-concept delivery to mesangial cells or podocytes [20–22]. However, these approaches generally lack engagement of a defined endogenous uptake mechanism capable of mediating robust and selective internalization, particularly within the glomerular endothelium.

Due to its large size and sensitivity to degradation, mRNA requires packaging into nanoparticles. Currently, lipid nanoparticles (LNPs) are the most widely used type of formulation. Upon intravenous administration, most LNP formulations possess a strong propensity for the liver. Biodistribution can be changed through adjustments of lipid composition and conjugation of targeting ligands [23,24], however, no strategy directed at glomerular targeting has been reported so far.

Across all types of oligonucleotides, there is thus a need to engage cell surface receptors, specifically present on glomerular endothelial cells. Next to use of endogenous ligands, such targeting can be achieved by antibodies, antibody-like binders or by small molecules, including peptides. Short peptides combine favorable pharmacokinetics with high modularity and tunable physicochemical properties. Peptides can either be novel sequences identified through screening approaches such as phage display or fragments of the original protein ligands. Systematic exploration of such peptide motifs represents an underdeveloped but promising strategy for glomerular targeting.

Here, we investigated whether peptide-mediated renal targeting of mRNA encoding an immunoregulatory cytokine can attenuate glomerular inflammation and improve disease outcomes. Newly developed low liver propensity LNPs functionalized with a peptide derived from the N-terminal domain of human lactoferrin (hLF) demonstrated renal accumulation and selective glomerular targeting following intravenous administration in mice. Mechanistically, this uptake was mediated through binding to the lactoferrin-binding lectin intelectin-1 (ITLN1), a cell-surface receptor involved in ligand internalization. At the cellular level, the hLF-derived peptide exhibited markedly enhanced uptake by differentiated glomerular endothelial cells. Receptor-targeted delivery of an LNP-formulated mRNA coding for IL-10 improved glomerular inflammation biomarkers in two mouse models of inflammatory kidney disease. In an inducible anti-glomerular basement membrane (anti-GBM) nephritis model, a single systemic administration of targeted IL-10 mRNA-LNPs after disease induction significantly reduced renal inflammation, improved kidney function, and ameliorated histopathological injury. Comparable anti-inflammatory effects were observed in a low-dose lipopolysaccharide (LPS)-induced model of renal inflammation. Collectively, these findings establish a novel glomerulus-targeted mRNA delivery platform and provide the first evidence that targeted IL-10 mRNA therapy can effectively modulate renal inflammation, highlighting its potential as a therapeutic strategy for glomerular inflammatory diseases.

## 2. Materials and Methods

### Materials

Peptides were purchased from EMC Microcollections or Genscript. Where indicated, peptides were labeled by N-terminal conjugation of 5(6)-carboxyfluorescein, Cy5.5, or DBCO, and C-terminally amidated. Identity and purity were checked by mass spectrometry and reversed-phase high-performance liquid chromatography. For intramolecular disulfide bond formation, lactoferrin-derived peptides containing two cysteine residues were dissolved in 50 mM Hepes (pH 8.0) at a concentration of 1-2 mM and incubated for 2 hours at 37 °C. Peptides without a disulfide bridge were dissolved in milli-Q water. Peptide concentrations were determined for fluorescein-labeled peptides by diluting the peptide 1000x in 0.5 M Tris HCl pH 8.8 and measuring the absorption at 492 nm, and for Cy5.5-labeled peptides by measuring the absorption at 675 nm, assuming respectively molar extinction coefficients of 75,000 M^-1^cm^-1^ and 209,000 M^-1^cm^-1^.

Cholesterol, distearoylphosphatidylcholine (DSPC), 1,2-dimyristoyl-sn-glycero-3-methoxypolyethylene glycol-2000 (DMG-PEG(2000)) and 1,2-distearoyl-sn-glycero-3-phosphoethanolamine-N-[amino(polyethylene glycol)-2000] (DSPE-PEG(2000)) were obtained from Avanti. Ionizable lipids Heptadecan-9-yl 8-((2-hydroxyethyl)(6-oxo-6-(undecyloxy)hexyl)amino)octanoate (SM-102) and CP-LC-1254 were obtained from Echelon Biosciences and Certest Biotec, respectively.

### Animals

C57Bl/6, BALB/c (Charles River), MRL/MpJ and MRL/lpr mice (The Jackson Laboratory) were housed under controlled conditions of temperature (21±1 °C), hygrometry (60±10%) and lighting (12 h per day). Animals were acclimatized in the laboratory for one week before the start of the experiments. All animals received care according to institutional guidelines, and all experiments were approved by the National and Institutional Ethics committees in the Netherlands (AVD103002015270; AVD10300202115246). In all mouse experiments, euthanasia was performed by cervical dislocation, followed by organ collection.

For fluorescent biodistribution studies, eight- to ten-week-old C57BL/6 mice were injected with 0.5 µmol/kg Cy5.5-labeled peptide. Some animals received an intraperitoneal injection with either 100 µl of 2 mg/kg LPS in 5% glucose solution, or only 5% glucose solution, 24 hours prior to injection of hLF peptide. Organs were removed and peptide distribution was analyzed using the In Vivo Imaging System (IVIS; Perkin Elmer).

### mRNA LNPs

Messenger RNA coding for either secreted nanoluciferase (SecNLuc), murine IL-10 (mIL10), human IL-10 (hIL10), or alexaFluo647-labeled dummy mRNA were synthesized by RiboPro. For de-immunization, these mRNAs were either synthesized as sequence-optimized variants (RiboStealth) or with nucleoside-modified m1Ψ-5’-triphosphate instead of UTP. Each mRNA was equipped with translation promoting 5ʹ and 3ʹ untranslated regions (UTRs), a 5ʹ anti-reverse capping analogue (ARCA), and a 150 nucleotide-poly-A-tail. All mRNA was stored at 1 µg/µL in nuclease-free water at −80 °C until use. Before use, the mRNA solution was thawed and stored on ice.

An ethanolic lipid mixture of ionizable lipid, DSPC, cholesterol, and PEG-lipid was rapidly mixed with an aqueous solution containing the mRNA at acidic pH. Subsequently, ethanol was removed and the mRNA-LNPs were neutralized by overnight dialysis against phosphate-buffered saline (PBS) at RT using Spectra/Por Biotech Cellulose Ester (CE) Dialysis Membrane with 100 kDa molecular weight cut-off (Spectrum). For certain experiments, the lipophilic fluorescent tracer DiD (Invitrogen) was incorporated into the LNPs by addition of the compound (1%) during the mixing process.

Targeted LNPs (T-LNPs) were prepared with slight adjustments of the post-coupling protocol previously established by Swart *et al.*[25]. In brief, dibenzocyclooctyne (DBCO)-conjugated peptides (Genscript) were conjugated to LNPs containing 1.5% DSPE-PEG2000-Az (Merck/Sigma), at a 1:1 molar ratio by incubation for 1 hour at 37 °C. These LNPs were kept at 4 °C for a maximum of 4 days. The hydrodynamic diameter and polydispersity index (PDI) were measured before and after conjugation of targeting moieties using the Zetasizer Nano Series ZS (Malvern Instruments). The mRNA concentration was determined using the Quant-iT RiboGreen RNA Assay Kit following the standard protocol (ThermoFisher). Encapsulation efficiency was determined by [total mRNA concentration – free mRNA] / [total mRNA concentration] × 100.

### Disease models

Inflammation was induced in 8- to 10-week-old female C57BL/6 mice (Charles River) by an intraperitoneal injection with 100 µl of 5.5 mg/kg LPS in 5% glucose solution. Animals were injected with 5 µg mRNA-LNPs 6 hours prior to the LPS injection and euthanized either 24 hours or 48 hours after the first injection. At the indicated time points, blood was collected from anesthetized mice via the retro-orbital venous sinus. Plasma was prepared by centrifugation of blood collected into anticoagulant-containing tubes, whereas serum was obtained by allowing blood to clot prior to centrifugation. Spot urine samples were collected immediately before sacrifice. Following euthanasia, organs were harvested post-mortem and processed for downstream analyses.

Anti-glomerular basement membrane (anti-GBM) disease was induced in C57BL/6 mice as described earlier [26]. In brief, male mice aged 8 weeks were subcutaneously immunized with 400 μL/kg of sheep IgG in Freund’s complete adjuvant (F5881, Sigma-Aldrich). After 4 days, the mice were intravenously injected with 130 μL of nephrotoxic serum (NTS) obtained from Probetex (PTX-001S). The next day, animals were injected with 5 µg mRNA-LNPs. Control mice were treated with vehicle (PBS in the corresponding volume). Spot urine and serum were collected at several time points during the study. Animals were euthanized 7 days after disease induction.

### Glomerular filtration rate (GFR) assessment

To assess GFR in the anti-GBM model at baseline and 3 days after disease induction, a transdermal fluorescence detector (MediBeacon) was placed on the shaved back and was used to measure and quantify the clearance of injected FITC-sinistrin, as previously described [27].

### Serum and urine biochemical assessment

Biochemical parameters were analyzed using quantification kits according to the manufacturers’ instructions, including blood urea nitrogen (BUN) using the BUN Colorimetric Detection Kit (EIABUN, ThermoFisher Scientific), creatinine by colorimetric detection kit (K625, BioVision) and aspartate transaminase (AST) using the colorimetric Aspartate Aminotransferase Activity Kit (ThermoFisher Scientific). Plasma or serum IL-10, IL-6 and urine MCP-1 were detected using ELISA kits for mIL-10 (Invitrogen), mIL-6 and mMCP-1 (Biotechne), as per the manufacturer’s instructions, as described below.

### Cryo Transmission Electron Microscopy

LNPs were characterized by cryo-transmission electron microscopy (cryo-TEM). A 3 μL aliquot of LNP suspension was applied to a holey carbon-coated grid, blotted to remove excess liquid, and plunge-frozen in liquid ethane using a Vitrobot (Thermo Fisher Scientific). Vitrification preserved the particles in their near-native hydrated state. Cryo-TEM imaging (JEOL1400 TEM, Jeol) was performed at 200 kV under low-dose conditions, and representative micrographs were analyzed to assess particle size, morphology, and structural uniformity.

### Cell culture and transfection

The human cervical carcinoma cell line HeLa was obtained from the American Type Culture Collection (ATCC) and cultured in Dulbecco’s Modified Eagle Medium with F-12 Nutrient Mixture (Ham) supplemented with 10% v/v fetal bovine serum (Gibco) at 37°C and 5% v/v CO_2_. Conditionally immortalized mouse and human glomerular endothelial cell lines were cultured and differentiated as previously described [28,29]. Subsequently, cells were incubated in medium with 10% fetal calf serum (FCS) containing fluorescently-labeled hLF, mLF or R9 at the indicated concentrations for 20 minutes at 37 °C. After peptide incubation, cells were washed with medium containing 10% FCS and were either directly analyzed by confocal laser-scanning microscopy, fixed for immunostaining, or detached by trypsinization and analyzed by flow cytometry.

Pre-activation of mGEnC was performed by adding 20 ng/mL TNF-α (Sigma) to the medium, after which cells were cultured for 16 hours, washed and used for the experiment. Co-incubation of 5 µM fluorescein-labeled hLF with 100 µg/mL Alexa Fluor 633-labeled transferrin (Invitrogen Molecular Probes) was performed for 10 minutes at 37 °C and 5% CO_2_. For certain experiments, cells were transfected with luciferase-encoding mRNA using Lipofectamine MessengerMAX following the manufacturer’s specifications (ThermoFisher Scientific). For mRNA-LNPs, medium was refreshed 2 hours prior to addition. Cells were cultured for 24 hours (or indicated time points) with LNPs before further experimentation.

Transfection with HA-tagged mouse or human ITLN1 pcDNA3.1 cDNA plasmids (GenScript) was performed using Lipofectamine 2000 (Invitrogen) according to the manufacturer’s protocol. Cells were used 48 hours after transfection.

### siRNA treatment

Treatment with ITLN1 or control siPool siRNA (siTools Biotech), containing a defined pool of thirty selected 21-mer siRNAs, was performed as described previously [30]. Shortly, mGEnC were transfected using DharmaFECT1 (ThermoFisher Scientific) and siPool siRNA, separately diluted in serum-free DMEM-HAM F12 (Invitrogen Life Technologies) and Opti-MEM 1 (Invitrogen Life Technologies), respectively. The combined solutions were added to the cells at a final concentration of 25 nM siRNA.

### Cell Viability Assay

Cell survival was determined using resazurin. Shortly, culture medium was replaced with medium containing 0.1 mg/mL resazurin (Sigma Aldrich) and incubated for 4 hours at 37 °C and 5% CO_2_. Subsequently, fluorescence was determined in the supernatant (excitation 540/25 nm, emission 620/40 nm).

### NanoGlo luciferase assay

The Nano-Glo Luciferase Assay (Promega) was performed according to the manufacturer’s instructions. Briefly, 12 μL supernatant of cells or tissue extracts was transferred to wells of a black flat bottom 384-well plate. The desired amount of Nano-Glo luciferase assay reagent was prepared by a 1:50 dilution of Nano-Glo luciferase assay substrate in Nano-Glo luciferase assay buffer, and 12 μL was transferred to the samples in the 384-well plate. Luminescence was measured using the SpectraMax Microplate Reader (Molecular Devices) after briefly shaking the plate, and values were corrected for the protein amount in case of tissue extracts.

### Peptide pull down assay

The DBCO-conjugated peptides were conjugated to PEG-Biotin-Az (Avanti) in a 1:1 molar ratio by incubation at 25 °C for 1 hour. For a peptide pull-down, ITLN1-expressing HeLa cells were collected by centrifugation, washed once with PBS and lysed in RIPA lysis buffer (ThermoFisher Scientific) supplemented with protease inhibitor cocktail (Roche). Lysates were cleared by centrifugation at 4 °C at 16,000 g for 15 minutes and protein concentration was measured by the Bradford method (Bio-Rad). Subsequently, 2 mg of cell lysate was incubated with 20 µL neutravidin beads for 1 hour at 4°C under gentle agitation for pre-clearing of the beads. Next, the cleared lysate was incubated with 12 μg of the respective biotin-peptide coupled to Neutravidin agarose beads (ThermoFisher Scientific) for 2 hours at 4 °C under gentle agitation. The immunoprecipitates were washed 3 times with lysis buffer and then twice with wash buffer (50 mM Tris-HCl pH 7.5; 0.1 mM EGTA). Proteins were eluted by resuspending washed immunoprecipitates in 30 μL of Laemmli SDS sample buffer (ThermoFisher Scientific) and incubating for 5 min at 95°C.

### SDS-PAGE and immunoblotting

Samples (20 µg protein total cell lysate or immunoprecipitates) were resolved by Novex Bis-Tris 4-12% SDS-PAGE (ThermoFisher Scientific) and transferred to nitrocellulose membranes. The membranes were blocked for 30 minutes with 5% (w/v) non-fat dry milk (NFDM; in TBS-T (Tris-HCl (200 mM, pH 7.6, 150 mM NaCl, and 0.1% (v/v) Tween-20) and immunoblotted overnight at 4 °C using the HA antibody (Clone 2-2.2.14; Invitrogen). Next, the blots were washed with TBS-T, incubated with peroxidase-labeled secondary antibodies (in 1% (w/v) NFDM/TBS-T) for 1 hour at room temperature. Following repeated washes, protein expression was visualized with chemiluminescence SuperSignal West reagent (ThermoFisher Scientific) using the ChemiDoc imaging system (Bio-Rad).

For assessing peptide conjugation to DSPE-PEG, samples (10 pg of peptide or peptide-conjugated PEG) were resolved by Novex 16% Tricine SDS-PAGE (ThermoFisher Scientific). Peptides were subsequently visualized using the Silver Stain Kit (Pierce) following the manufacturer’s instructions.

### Real-time quantitative PCR (RT-qPCR)

Total RNA was obtained using the InnuPrep Kit (InnuScreen) according to the manufacturer’s instructions and stored at -80 °C. Gene expression was analyzed by a two-step RT-qPCR, consisting of cDNA synthesis using the iScript Reverse Transcription Supermix (Biorad) according to the manufacturer’s instructions, followed by a qPCR using the Universal SYBR Green kit (Bio-Rad) on an ABI PRISM 7500Fast (Perkin Elmer). The thermal profile consisted of an initial incubation of 25 seconds at 95 °C, and then by 40 cycles of 15 seconds at 95 °C, 1 minute at 60 °C, followed by a melting-curve analysis. Differences between groups were calculated by the 2^−ΔΔCt^ method [31], with *Rnap2* as reference gene. The sequences of the primers used are listed in Table 1.

**Table 1.**
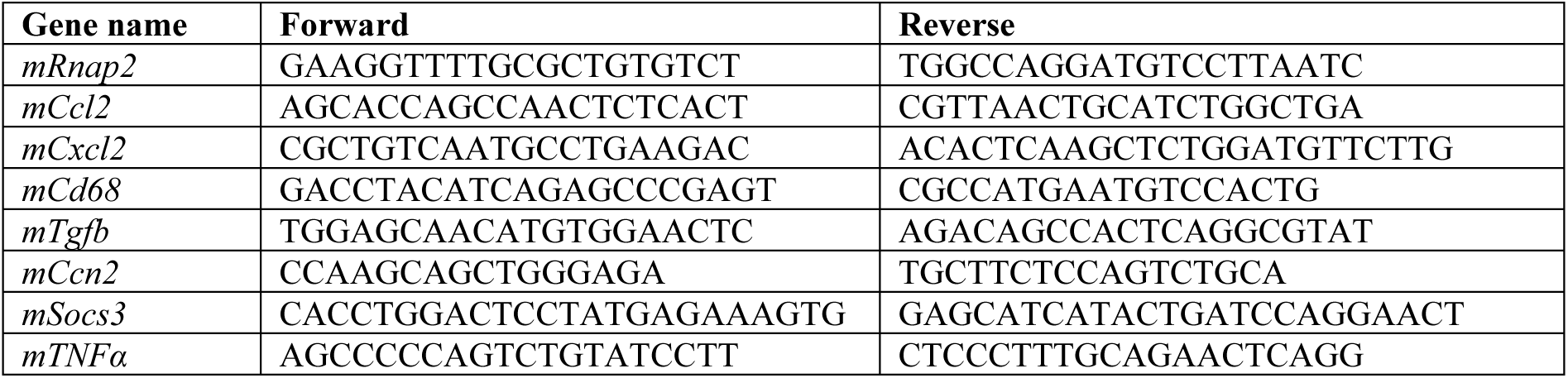
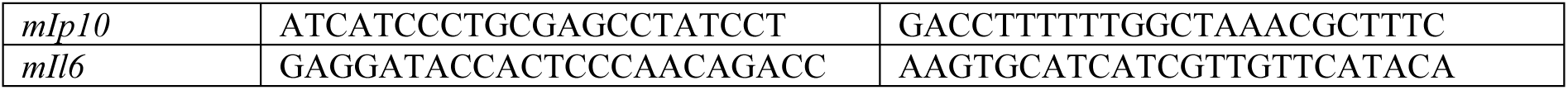
Primers used for RT-qPCR.

**Table 1.** Primary structure of the peptides that were used in this study.

| **Peptide (net charge)** | **Sequence** |
|---|---|
| hLF (7+) | Ac-KCFQWQRNMRKVRGPPVSCIKR-NH<sub>2</sub><sup>*</sup> |
| Cy5.5-hLF (7+) | Cy5.5 – KCFQWQRNMRKVRGPPVSCIKR-NH<sub>2</sub><sup>*</sup> |
| Fluo-hLF (7+) | Fluo – KCFQWQRNMRKVRGPPVSCIKR-NH<sub>2</sub><sup>#*</sup> |
| Fluo-mLF (5+) | Fluo- KCLRWQNEMRKVGGPPLSCIKR-NH<sub>2</sub><sup>#*</sup> |
| Fluo-R9 (9+) | Fluo – RRRRRRRRR-NH<sub>2</sub><sup>#*</sup> |
| hLF-v5 (4+) | Ac-RKVRGPPVSCIKRDS-NH<sub>2</sub><sup>*</sup> |
| DBCO-hLF-v5 (4+) | DBCO - RKVRGPPVSCIKRDS-NH<sub>2</sub><sup>*</sup> |

\*Ac-indicates an N-terminal acetylation, -NH2 indicates a C-terminal amide, <sup>#</sup>Fluo indicates an N-terminal carboxyfluorescein

### Immunostaining

Cells were fixed for 20 minutes with 4% paraformaldehyde and, if indicated, permeabilized for 15 minutes using 0.3% Triton X-100. Cells were blocked for 30 minutes with PBS containing 1% bovine serum albumin (BSA). Subsequently, cells were stained for 1 hour with the primary anti-ITLN1 (AF4254, R&D Systems) or anti-LRP-1 antibody (EPR3724, Abcam) diluted in PBS containing 1% BSA, washed with PBS, and stained for 1 hour using the appropriate Alexa Fluor-labeled secondary antibody (Invitrogen Molecular Probes) diluted in PBS containing 1% BSA. After washing, cells were covered with PBS containing 1% BSA and analyzed by confocal laser-scanning microscopy as described below. All steps were performed at room temperature.

For tissues, 2 µm cryosections of frozen organs were cut and fixed for 10 minutes using ice-cold 100% acetone and, if indicated, incubated for 15 minutes using 0.3% Triton X-100. Cryosections were blocked for 30 minutes with PBS containing 5% serum (corresponding to the species of the secondary antibody). Subsequently, cryosections were stained with anti-ITLN1 (R&D Systems) and detected with the appropriate Alexa Fluor-labeled secondary antibody (Invitrogen Molecular Probes), as described above, diluted in PBS containing 5% serum. After the final washing step, cryosections were covered in Vectashield mounting solution (Vecta Laboratories) and analyzed by confocal laser-scanning microscopy as described below.

For glomerular distribution of DiD-labeled LNPs, 5 µm cryosections of frozen kidneys were cut, dried and directly imaged using confocal laser-scanning microscopy.

### Histology

Tissues were harvested and immediately fixed in 10% neutral-buffered formalin for 24– 48 h at room temperature. Following fixation, samples were dehydrated through a graded ethanol series (70%, 80%, 95%, and 100%), cleared in xylene, and infiltrated with molten paraffin using a standard automated tissue processor. Tissues were subsequently embedded in paraffin blocks and allowed to solidify at room temperature.

Paraffin blocks were sectioned at 3–5 μm thickness using a rotary microtome. Sections were mounted onto positively charged glass slides and dried overnight at 37 °C or for 1 hour at 60 °C prior to further analysis. For histological or immunohistochemical staining, sections were deparaffinized in xylene, rehydrated through a graded ethanol series to water, and subjected to the appropriate downstream staining procedures.

For hematoxilin and eosin (HE) staining, sections were deparaffinized and re-hydrated. Sections were transferred to distilled water, stained with hematoxilin (Sigma), transferred to ethanol and counterstained with eosin. After transferring to xylene, sections were mounted in xylene-based mounting medium (Pertex, VWR). Pictures were taken on an Axio observer with Sample Finder AI (Zeiss) equipped with Plan-Neofluar 10x/0.30 Ph1 and Plan-Apochromat 20x/0.8 20x lenses.

For PAS staining, sections were oxidized in 0.5% periodic acid solution for 5 minutes, rinsed in distilled water, and subsequently incubated with Schiff’s reagent for 15 minutes at room temperature. Following washing in running tap water for 5 minutes, sections were counterstained with Mayer’s hematoxylin, dehydrated through graded ethanol solutions, cleared in xylene, and mounted with a permanent mounting medium. Stained sections were examined by light microscopy for assessment of kidney morphology, including glomerular and tubular alterations. The extent of glomerular involvement was quantified using a semi-quantitative scoring system: 0 = normal; 1 = <25% of the glomerulus affected; 2 = 26-50% affected; 3 = 51-75% affected; and 4 = >75% affected. Alternatively, the percentage of affected or severely affected glomeruli was calculated relative to the total number of glomeruli examined. For each mouse, 100-200 glomeruli were evaluated.

For immunostaining of paraffin-embedded tissue sections, antigen retrieval was performed in 10 mM citrate buffer (pH 6.0) by microwave heating for 10 minutes, followed by cooling to room temperature. Sections were blocked with 5% normal serum and incubated overnight at 4 °C with rat anti-mouse F4/80 primary antibody (Clone Cl:A3-1, NovusBio). Following PBS washes, sections were incubated with an Alexa Fluor-conjugated secondary antibody for 1 hour at room temperature in the dark. Nuclei were counterstained with DAPI (1 μg/mL) for 5 minutes. Slides were mounted using Fluoromount mounting medium (ThermoFisher Scientific) and imaged using a fluorescence microscope under identical acquisition settings for all samples. Renal macrophage infiltration was assessed by quantification of F4/80-positive cells. Positive cells were counted in 5-10 fields of view per mouse at 20× magnification, and the average number of F4/80-positive cells per field was calculated.

### In situ hybridization

RNAscope (Advanced Cell Diagnostics) was carried out on paraffin-embedded sections according to manufacturer’s instruction. Kidneys from vehicle and IL-10 T-LNP treated C57Bl6/J mice were stained using probes against mouse IL-10.

### Confocal Laser-Scanning Microscopy

Confocal laser-scanning microscopy was performed using a TCS SP5 confocal microscope (Leica Microsystems) equipped with an HC Plan-Apochromat 63× 1.2 NA Corr water immersion lens, or a LSM900 confocal microscope (Zeiss) equipped with a C-Apochromat 40x 1.2 NA water immersion, and Plan-Apochromat 63x 1.4 NA oil immersion lens. Where applicable, live cells were maintained during the measurement at 37 °C on a temperature-controlled microscope stage. For scoring, the fluorescence intensity of >50 cells was quantified for each condition in 3 independent experiments.

### Flow Cytometry

After detachment by trypsinization, cells were washed by centrifugation with medium containing 10% FCS, and fluorescence of approximately 10,000 gated cells was measured using a FACSCalibur flow cytometer (BD Biosciences). Subsequently, analysis of the gated cell population was performed using FlowJo software. For immunostaining, detached cells were blocked for 30 minutes with PBS containing 1% BSA. Cells were stained for 1 hour with the anti-ITLN1 (R&D Systems) or anti-LRP-1 (Abcam), diluted in PBS containing 1% BSA, and washed by centrifugation with PBS. Subsequently, cells were stained for 1 hour using the appropriate Alexa Fluor-labeled secondary antibody diluted in PBS containing 1% BSA. All steps were performed on ice. After washing by centrifugation, cells were resuspended in PBS containing 1% BSA and directly measured.

### ELISA

IL-10 was measured using the mouse ELISA kit (Invitrogen). IL-6 and MCP-1 were measured using the mouse IL-6 and mouse MCP-1 DuoSET ELISA (Biotechne), respectively. ELISAs were performed according to the manufacturers’ protocols converted to a 384-wells plate. Briefly, a Nunc MaxiSorp flat-bottom 384-well plate (ThermoFisher Scientific) was coated with capture antibody overnight at 4 °C. After washing with ELISA washing buffer (0.05% Tween-20 in PBS), wells were blocked for 1 hour with 1% BSA in 1x PBS at room temperature. After washing, wells were incubated with the standards or samples (diluted in 1% BSA) for 2 hours at room temperature. After washing, detection antibody was added to the wells and incubated for 1 hour at room temperature. Subsequently, wells were washed and incubated for 30 minutes with an HRP-conjugated antibody at room temperature. After washing, wells were incubated with 3,3’,5,5’-Tetramethylbenzidine (TMB; ThermoFisher Scientific) for 5-10 minutes and the reaction was stopped with H_2_SO_4_. Absorbance was measured using a SpectraMax iD3 plate reader (Molecular Devices) at 450/20 nm.

## 3. Results

### 3.1. ITLN-1 mediates uptake of hLF peptide in glomerular endothelial cells

Cationic cell-penetrating peptides (CPPs) had been reported to distribute to the kidneys upon systemic injection [32]. However, no information on the targeted cell types had been provided. Given their relevance for kidney diseases, we therefore exposed conditionally immortalized mouse glomerular cells (mGEnC) to fluorescein-labeled analogs of nona-arginine (R9) and a human lactoferrin-derived CPP (hLF) [33]. We considered hLF an interesting peptide candidate as prior research had demonstrated an involvement of heparan sulfates in uptake [34] and the peptide has a lower charge density than R9, thereby lowering the risk of side effects. hLF displayed a markedly more efficient, dose-dependent uptake than R9 (**Fig. 1A**). Since in other cells, R9 is the more effective CPP [33–35], this finding led us to suspect that the activity may not be CPP-related, and thus rather dependent of specific peptide-protein interactions. Therefore, we also examined the mouse variant of hLF (mLF), which carries a lower net positive charge and does not show uptake by cells such as HeLa cells (**Table 1**). Suprisingly, uptake of mLF in mGEnC was comparable to hLF. No toxicity could be observed for any of the peptides (**Fig S1A**). Within mGEnC, the hLF and mLF peptides produced a punctate fluorescence, consistent with endocytic internalization (**Fig. 1A**, right panels). In order to obtain information about the endocytic route, hLF was co-incubated with fluorescently labeled transferrin a marker for clathrin-dependent endocytosis (**Fig. S1B**). Remarkably, both molecules showed complete overlap. This restriction to one particular endocytic route is unusual for CPPs which typically show simultaneous entry via multiple endocytic pathways [35]. Overall, these results point towards an uptake mechanism different from the one of CPPs, which should be primarily driven by charge density and instead support a receptor-mediated mechanism of entry. We therefore examined glomerular endothelial cells for expression of two previously described lactoferrin receptors: intelectin-1 (ITLN-1) and low-density lipoprotein receptor–related protein 1 (LRP-1) [36,37]. ITLN-1 was readily detectable on the plasma membrane (**Fig. 1B**, left panels) and was abundantly present within the cytoplasm (**Fig. 1B**, right panels). By comparison, LRP-1 expression was not detectable by flow cytometry or confocal microscopy. Although direct visualization of co-localization between ITLN-1 and fluorescein-labeled hLF was not feasible due to unsuccessful peptide fixation, co-incubation of fluorescent transferrin with hLF (**Fig. S1B**) combined with ITLN-1 immunostaining (**Fig. S1C**) revealed prominent intracellular co-localization of hLF and ITLN-1 with transferrin-containing vesicles.

**Fig. 1.**
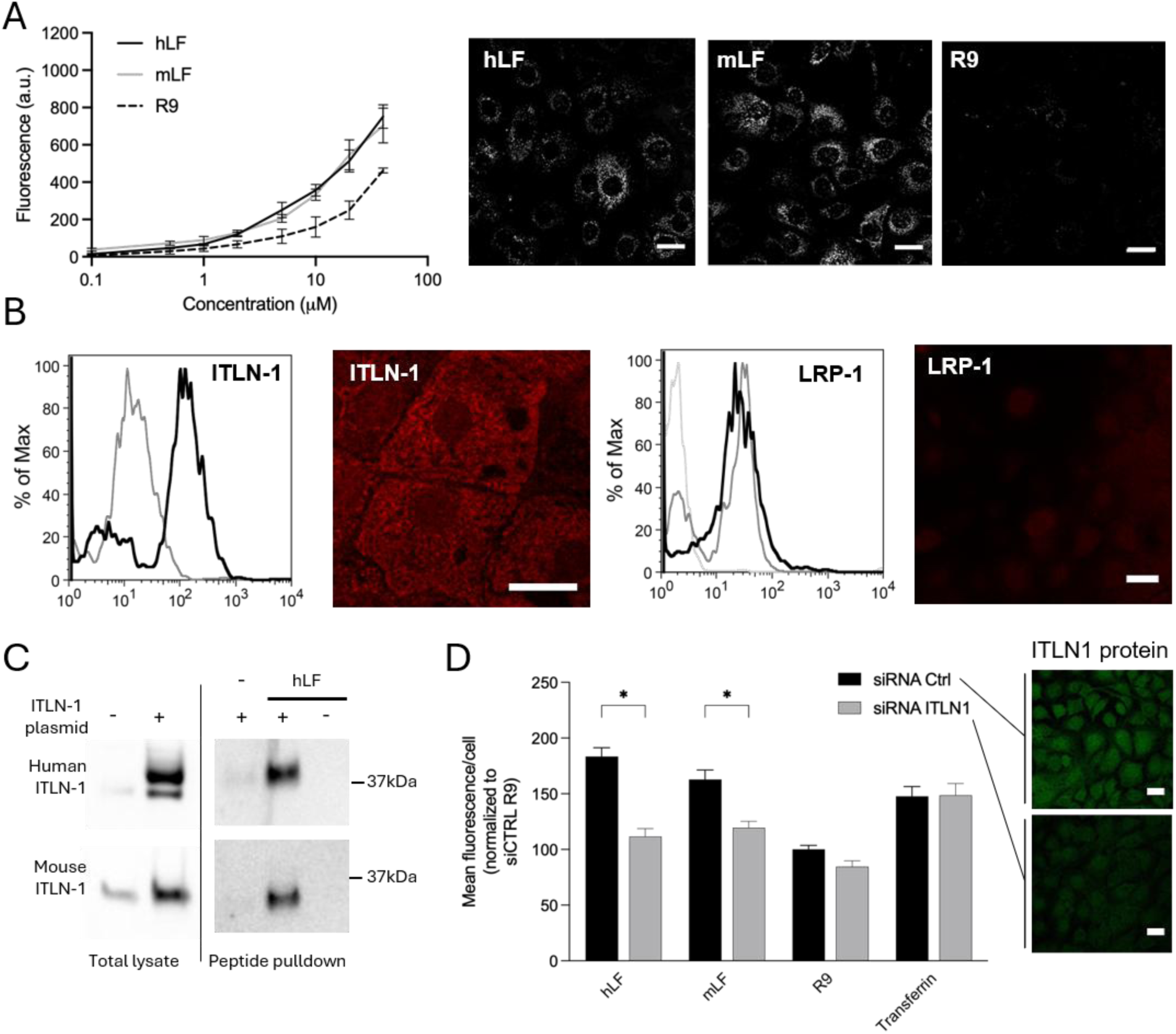
Mouse glomerular endothelial cells show a selective uptake of lactoferrin-derived peptides via intelectin-1 (ITLN-1). (**A**) Mouse glomerular endothelial cells (mGEnC) were incubated with the indicated concentrations of fluorescein-labeled human (hLF) and mouse lactoferrin-derived peptides (mLF), and nonaargine (R9). Cells were analyzed using flow cytometry, for which the median fluorescence intensity is depicted (error bars = SEM, n=3). The right panels show representative images of the cellular uptake. (**B**) mGEnC were fixed, stained with a polyclonal antibody against ITLN-1 or a monoclonal antibody against low density lipoprotein receptor related protein 1 (LRP-1) and analyzed using flow cytometry (left panel). Cells stained with only the secondary antibody were used as control (grey line, ITLN-1), or isotype control and only secondary antibody (grey line and light grey line, respectively, LRP-1). In addition, fixed and permeabilized cells were stained, and visualized by confocal microscopy (right panel). (**C**) Peptide pull down of hLF-v5, using human and mouse ITLN-1 expressing HeLa cells or non-transfected cells (CTRL). The binding was analyzed with anti-HA antibody. Representative immunoblots are shown for total cell extracts (left panel) and the pull-down samples (right panel). (**D**) Pre-treatment of mGEnC with ITLN-1 siRNA or control siRNA was followed by incubation with 5 µM of the indicated fluorescein-labeled peptides or Alexa Fluor 633-labeled transferrin. Cells were visualized by confocal microscopy (right panel), and the fluorescence intensity of >50 cells was quantified for each condition in 3 independent experiments (left panel, error bars = SEM; \**p* < 0.05). Scale bars, 30 µm.

To substantiate the interaction of hLF with ITLN-1, we overexpressed human and mouse ITLN-1 in HeLa cells and performed peptide pull-down assays on cell lysates using beads conjugated to hLF. For these experiments, a slightly shorter peptide variant, hLF-v5 (**Table 1**), was used. This peptide lacks the disulfide bridge and corresponds to residue 46-60 in the N-terminal loop of human lactoferrin. Both human and mouse ITLN-1 were efficiently pulled down by hLF-v5, confirming direct interaction of the peptide with the receptor (**Fig. 1C**). In addition, the full-length hLF inhibited hLF-v5 binding to mouse ITLN-1 in a dose-dependent manner (**Fig. S1D**), indicating that both peptides bind to the same receptor domain. To directly assess the role of ITLN-1 in peptide uptake, ITLN-1 expression was silenced in mGEnCs using siRNA, resulting in near-complete protein knockdown (**Fig. 1D, right panel**). Loss of ITLN-1 markedly reduced cellular uptake of both hLF and mLF compared with cells treated with control siRNA, whereas uptake of R9 and transferrin was unaffected (**Fig. 1D, bar graph**). These findings demonstrate that ITLN-1 mediates the uptake of hLF and mLF and indicate that this uptake mechanism is distinct from those utilized by other cell-penetrating peptides.

Interestingly, treatment of mGEnC with TNFα, which induces a pro-inflammatory state, increased ITLN-1 expression (**Fig. 2A**). In line with this, treatment of mGEnC with TNFα also increased uptake of hLF shown both by flow cytometry (**Fig 2B**, left panel) and confocal microscopy (**Fig. 2B**, right panel). The effect of TNFα on R9 uptake was minor and not visible by confocal microscopy. TNFα did not significantly affect transferrin uptake, indicating that general clathrin-mediated endocytosis was unchanged. Finally, kidney cryosections from BALB/c (healthy), MRL/MpJ (16-week-old with no to mild proteinuria) and MRL/lpr mice (16-week-old with severe proteinuria) representing distinct disease backgrounds were stained for ITLN-1. Under all these conditions, the protein could also be detected on the organ level and localized prominently to glomeruli (**Fig. 2C**). In addition, intravenous injection of Cy5-labeled hLF peptide revealed an increased biodistribution to the kidneys of LPS-injected mice (**Fig S2**).

**Fig. 2.**
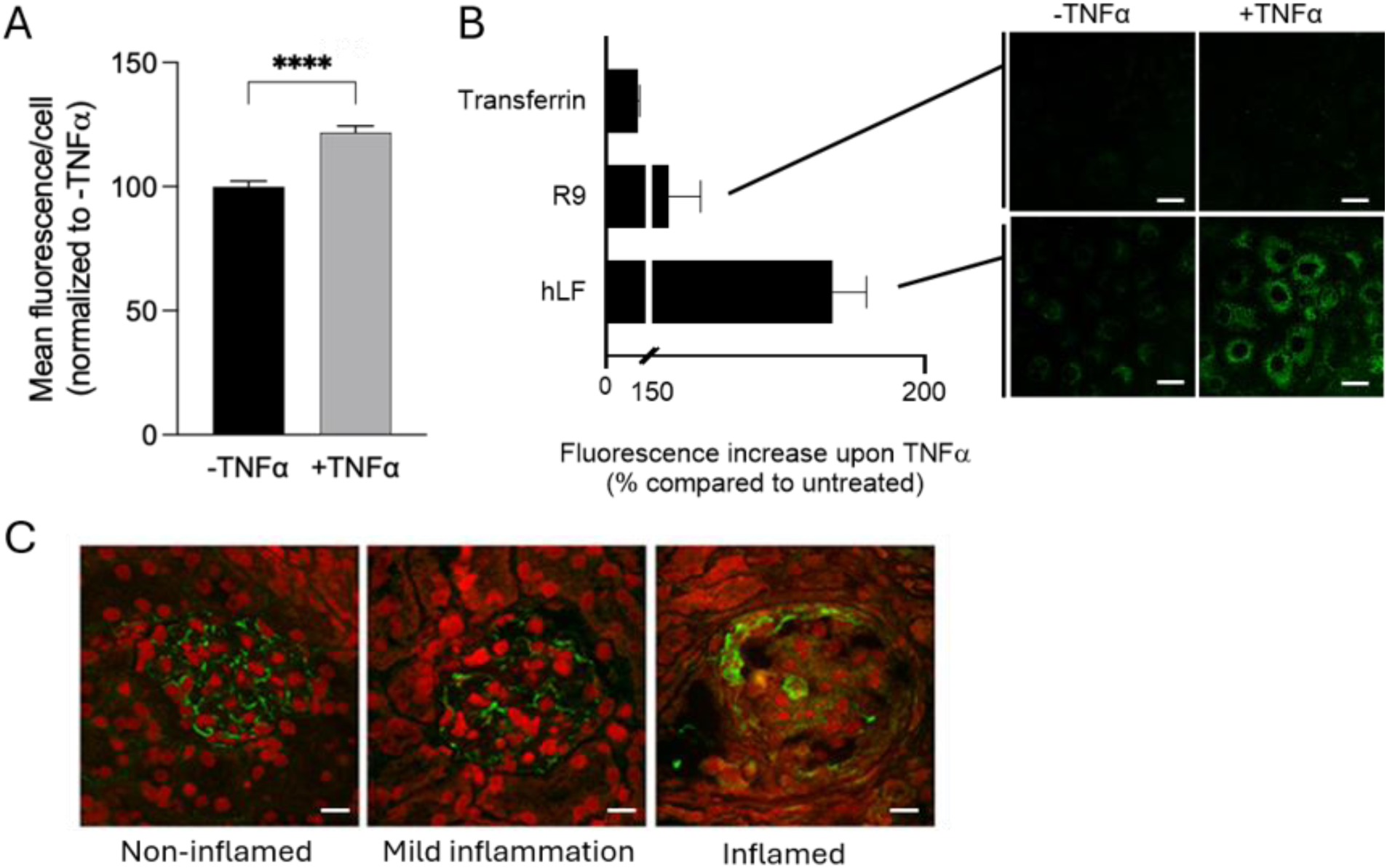
Intelectin-1 (ITLN-1) is upregulated under inflammatory conditions. (**A**) mGEnC were treated for 24 hours with 20 ng/mL TNF-α, and subsequently stained for ITLN-1. Cells were analyzed by confocal microscopy and the fluorescence intensity of >50 cells was quantified for each condition in 3 independent experiments (error bars = SEM; \*\*\*\**p* < 0.0001). (**B**) mGEnC were treated for 24 hours with 20 ng/mL TNF-α, and subsequently incubated with the indicated fluorescein-labeled peptides or Alexa Fluor 633-labeled transferrin. Cells were analyzed by flow cytometry (left panel, for which the percentage of fluorescent signal compared to untreated cells is depicted; error bars = SEM, n=3) or visualized by confocal microscopy (right panel). Scale bars, 30 µm. (**C**) Frozen mouse kidney sections of normal BALB/c and MRL/MpJ mice (background strain), and MRL/MpJ-Faslpr mice that had developed lupus-associated glomerular inflammation, were stained for ITLN-1 (green) demonstrating expression in glomeruli; nuclei were stained by DRAQ5 (red). Scale bars, 10 µm.

Together, these findings demonstrate that hLF represents a peptide that targets glomerular endothelial cells in an inflamed state through ITLN-1 binding.

### 3.2. hLF facilitates targeted delivery of mRNA-LNPs to glomerular cells

Whereas small RNA therapeutics such as antisense oligonucleotides and siRNA can be targeted through direct conjugation of a targeting ligand, mRNA requires encapsulation in LNPs for efficient delivery and endosomal escape. Yet, targeting of classical LNP formulations is hampered by the inherent liver retention. We developed a low-liver propensity LNP formulation (*DeLiver LNP*) that demonstrated significantly reduced liver accumulation in comparison to a classical LNP formulation upon intravenous injection in mice (**Fig. S3A**). Of note, neither of the LNP formulations generated substantial bioluminescence in the kidneys.

Next, targeted LNPs (T-LNPs) were generated by conjugation of DBCO-linked hLF-v5 to these DeLiver LNPs containing DSPE-PEG-azide, via click chemistry (**Fig. 3A**). Gel electrophoresis confirmed that under the applied conjugation conditions, more than 95% of the peptide was successfully conjugated to the PEG-lipid (**Fig. S4A**). Unconjugated mRNA-LNPs demonstrated an average size of approximately 100 nm and mRNA encapsulation efficiency of 80-90% (**Fig 3B**). Whereas hLF-v5 conjugation slightly increased the size, encapsulation efficiency could not be measured due to interference in the assay caused by binding of the peptide to the dye. To evaluate stability, we monitored the particle size of the DeLiver LNPs, with or without hLF-v5 conjugation, over a 2–4-week period. DeLiver LNPs maintained a stable size throughout the 4-week duration, and conjugation with hLF-v5 did not compromise LNP stability in terms of size (**Fig. S4B**) In addition, cryo-TEM was used to demonstrate that the LNP formulation possessed a double lipid layer, as expected for the lipid composition [38] (**Fig. 3C**).

**Fig. 3.**
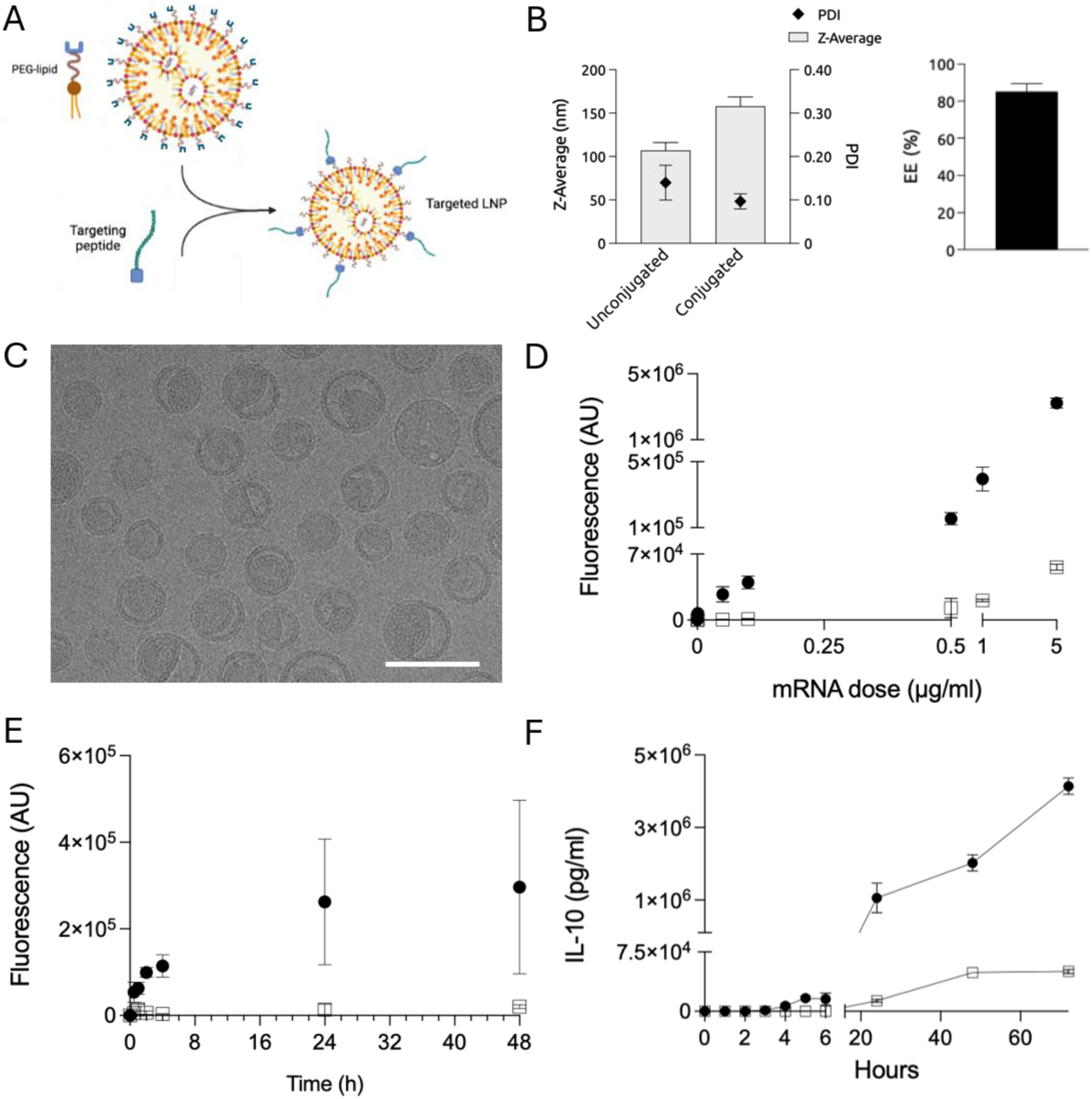
Formulation characteristics and stability of targeted LNPs. (**A**) Schematic of LNP formulation depicting post-conjugation of hLF to the PEG lipid after LNP formulation. (**B**) Average size and PDI of LNPs with and without conjugation to hLF-v5 (error bars = SD, n=2-5). (**C**) Representative cryo-TEM image of the targeted LNPs. (**D**) Dose-dependent delivery of non-targeted (white squares) or targeted (black dots) mRNA-LNPs labeled with the lipophilic tracer DiD. Fluorescence was measured after 24 hours in extracts from hGEnC incubated with the indicated doses. Scale bar, 100 nm. (**E**) Time-dependent delivery of DiD-labeled non-targeted (white squares) or targeted (black dots) mRNA-LNPs. hGEnCs were incubated with 1 µg mRNA/mL for the indicated periods. (**F**) IL-10 levels in hGEnC at different timepoints after adding non-targeted or targeted LNPs containing mouse IL-10 mRNA. Data from panels D-F represent mean ± SD of 1 independent experiment performed in triplicates.

To assess whether T-LNPs were similarly taken up in hGEnCs, cells were incubated with T-LNPs formulated with DiD. T-LNPs showed dose-dependent uptake, detectable at concentrations as low as 0.05 µg/mL mRNA (**Fig. 3D**). In line with receptor-mediated uptake, non-conjugated LNPs only showed little uptake for this cell type. Confocal microscopy of T-LNP encapsulatingAlexaFluor647-labelled mRNA confirmed intracellular and perinuclear localization of numerous AF647-positive puncta (**Fig. S4D**). We then assessed the kinetics of LNP uptake. T-LNPs, labeled with DiD, resulted in detectable delivery within 2 hours, which continued to increase up to 48 hours (**Fig. 3E**). Non-conjugated LNPs again failed to show significant delivery at any time point.

To determine whether the delivered mRNA translated into functional protein, we examined time-dependent induction of IL-10 expression. We selected IL-10 as a functional anti-inflammatory protein as it provides a highly promising therapeutic perspective. IL-10 is an immune-suppressive cytokine in inflammatory diseases, however to this point therapeutic use has been compromised to the ineffectiveness and side effects upon systemic application [8,39,40]. For T-LNPs, IL-10 was detectable in the supernatant within 4–6 hours, reaching maximal levels between 24 and 48 hours. In contrast, non-conjugated LNPs displayed substantially lower IL-10 levels, detectable only after 24–48 hours (Fig. 3F). Of note, LNPs were stable in terms of activity for 2-4 weeks (**Fig. S4C**).

Since we had already demonstrated upregulation of ITLN1 in glomerular endothelial cells during inflammation, we subsequently compared kidney biodistribution of T-LNPs in healthy mice and in mice with LPS-induced glomerular inflammation. LPS-treated mice displayed enhanced bioluminescence in isolated kidneys (**Fig. S3B**), indicating increased mRNA delivery and protein expression of luciferase. To corroborate targeting efficiency, unconjugated and T-LNPs were formulated with the fluorescent lipid DiD. Importantly, the T-LNPs showed a markedly reduced circulating concentration, suggesting increased uptake (**Fig. 4A**). We did not detect any DiD fluorescence in the urine, confirming that the LNPs do not cross the renal filtration barrier. Confocal microscopy of cryosections from mice injected with DiD-labeled T-LNPs confirmed localization within glomeruli (representative image in **Fig. 4B**).

**Fig. 4.**
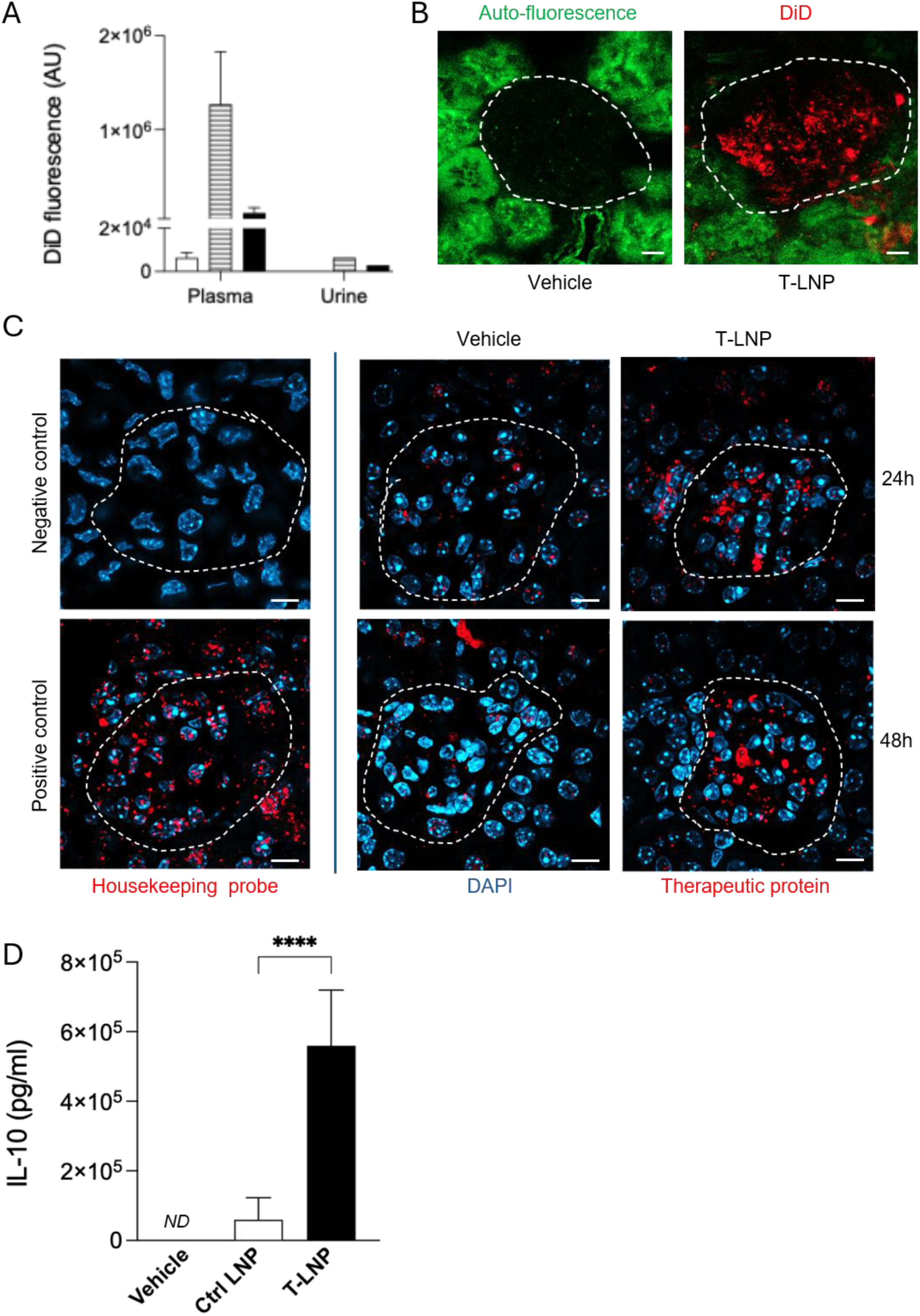
Targeted LNPs achieve enhanced delivery and protein expression in glomeruli. (**A**) Circulating levels of DiD-labeled non-targeted (dashed bar) and targeted (black bar) mRNA-LNPs at 4 hours after injection. The white bar is from control, non-injected animals (error bars = SD, n=2-5). Scale bars, 10 µm. (**B**) Localization of DiD-labeled mRNA-LNPs in glomeruli (indicated with dotted line) of kidney cryosections. Organs were collected at 4 hours after injection of vehicle or targeted LNP (T-LNP). (**C**) In situ hybridization of mouse kidney cortex from vehicle and T-LNP injected mice, labeled as indicated. Scale bars, 10 µm. (**D**) Circulating IL-10 levels in plasma of mice at 6 hours after injection with vehicle or with 5 µg (0.25 mg mRNA/kg) of non-targeted (Ctrl) or targeted LNPs (T-LNP) (error bars = SD, n=9 for Ctrl and n=12 for T-LNP; \*\*\*\**p*<0.0001).

To assess delivery of IL-10 mRNA, we administered T-LNPs containing IL-10 mRNA and performed RNAScope on paraffin embedded kidney sections. Increased glomerular localization of IL-10 mRNA was detected in glomeruli of IL10-T-LNP-injected mice compared to vehicle control mice (examples shown in **Fig. 4C**). Finally, we demonstrate effective delivery as T-LNPs induced substantially higher plasma IL-10 levels than unconjugated LNPs, achieving concentrations considered clinically relevant (**Fig. 4F**).

### 3.3. Targeted IL-10 mRNA delivery attenuates glomerular inflammation in mice

To assess the efficacy of IL10-T-LNPs in a clinically relevant setting, we evaluated their therapeutic effect in the anti-GBM nephritis mouse model. Mice received IL10-T-LNPs one day after induction of anti-GBM nephritis and were monitored for up to 7 days (**Fig. 5A**). We observed no effect of the treatment on body weight on day 7 (**Fig. 5B**). Treatment induced robust circulating IL-10 protein levels at day 1 (6 hours after LNP injection), which declined by day 2 but remained above background levels of vehicle-treated mice (**Fig. 5C**). The urinary albumin-to-creatinine ratio (uACR) was also substantially reduced on days 3 and 7 compared to vehicle-treated animals (**Fig. 5D**). Similarly, BUN levels were reduced in IL10-T-LNP-treated mice compared with vehicle controls within one day, which persisted until day 7 (**Fig. 5E**). Of note, BUN levels of treated mice already returned to healthy baseline values by day 3. Serum creatinine levels were markedly and persistently decreased from day 1 onwards, and in fact returned to healthy levels by day 2 (**Fig. 5F**). GFR, measured in mice on day 1 (vehicle) and day 3 (vehicle and IL10-T-LNP), showed significant improvement in IL10-T-LNP-treated mice (**Fig. 5G**). Finally, urinary MCP-1 levels, measured as a marker of renal inflammation, remained below the detection limit in IL10-T-LNP-treated animals, whereas vehicle-treated mice exhibited significant MCP-1 levels on day 3, indicating ongoing inflammation (**Fig. 5H**). In a follow-up experiment, we demonstrated that the therapeutic efficacy of IL10-T-LNPs in anti-GBM nephritis was comparable to that of dexamethasone a highly potent corticosteroid with even greater anti-inflammatory activity than prednisolone, which is more commonly used in clinical practice. Similar improvements in uACR, BUN, serum creatinine, and GFR were observed in both treatment groups, highlighting the robust therapeutic efficacy of IL10-T-LNPs (**Fig. S5**).

**Fig. 5.**
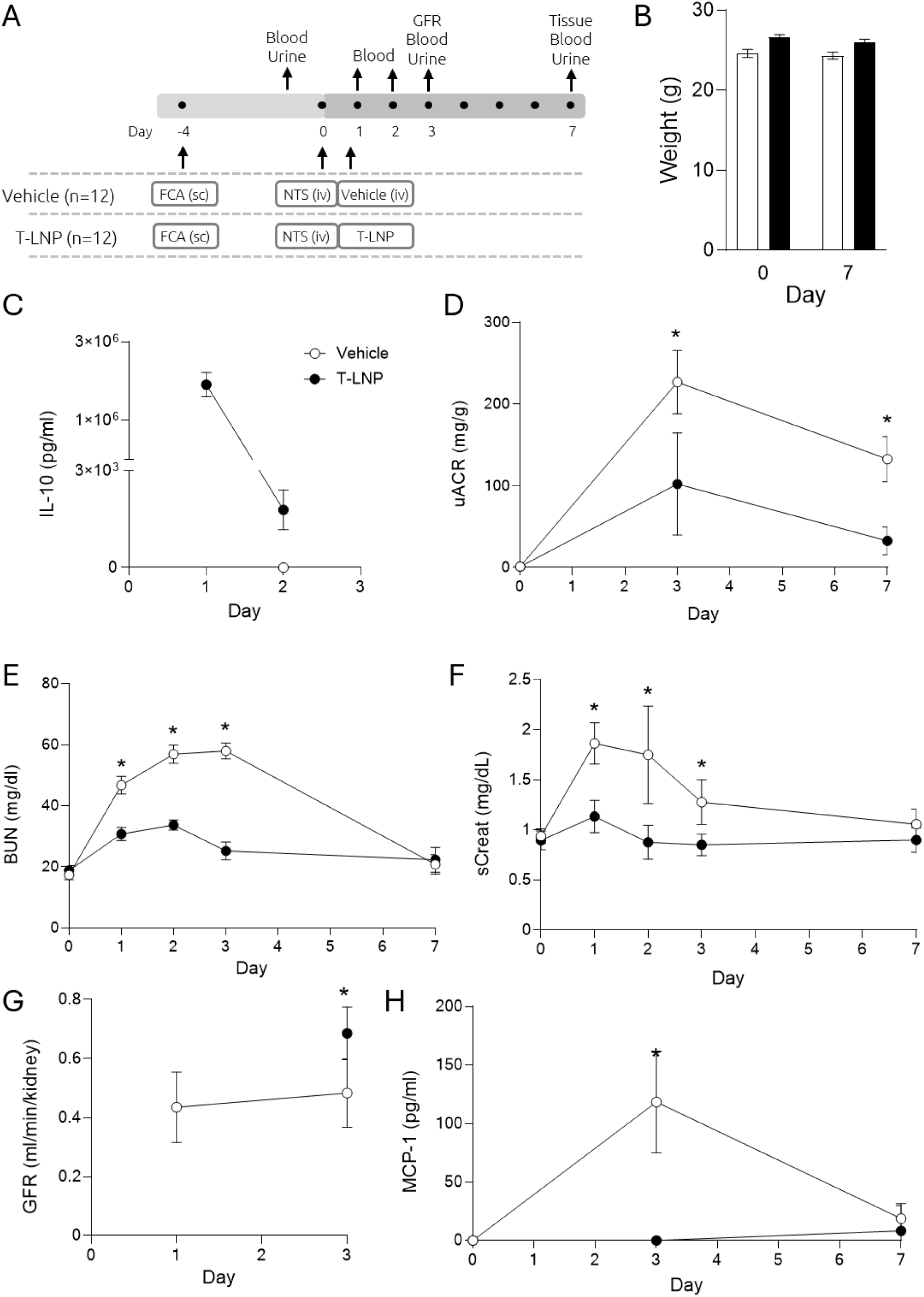
IL10-T-LNPs improve renal function in a mouse model for anti-GBM nephritis. (**A**) Treatment scheme for the anti-GBM mouse model. NTS, nephrotoxic serum; FCA, Freund’s complete adjuvant; n=12 per group. (**B**) Average weight of the mice at the start (day 0) and end (day 7) of the experiment. White bars are vehicle group; black bars are T-LNP treated group. (**C**) Circulating IL-10 levels determined in plasma of vehicle and T-LNP-treated mice at days 1 and 2. (**D**) Urinary albumin/creatinine ratio (uACR) determined in spot urine at day 0, 3 and 7. (**E-F**) Circulating blood urea nitrogen (BUN) (E), and serum creatinine (F) were measured in serum from mice treated with vehicle or T-LNPs, at indicated timepoints. (**G**) GFR was measured in multiple mice at day 1 (vehicle) and day 3 (vehicle and IL10-T-LNP). (**H**) Urinary MCP-1 levels were measured at day 0, 3 and 7. For all panels, error bars = SD; \**p* < 0.05.

To assess the effect of IL10-T-LNP treatment on renal histopathology in anti-GBM nephritis, glomerular injury was quantified and compared to the vehicle-treated group (**Fig. 6A**). IL10-T-LNP-treated animals exhibited a marked reduction in both the overall glomerular injury score and the percentage of affected glomeruli. Notably, severe glomerular lesions were virtually absent in the IL10-T-LNP-treated group (**Fig. 6B** and **Fig. S6**). To further evaluate the renal inflammatory response, we analyzed the expression of a panel of established pro-inflammatory genes (**Fig. 6C**). At day 7, expression levels of genes coding for the pro-inflammatory mediators CCL2 (MCP-1) and CXCL2, the macrophage marker CD68, and the pro-fibrotic and inflammation-associated cytokine TGF-β1 were significantly reduced in kidneys of IL10-T-LNP animals compared to vehicle controls. In contrast, expression of *Ccn2* coding for the fibrotic marker CTGF was not significantly altered, consistent with the absence of overt fibrosis at this stage of disease progression, which typically becomes apparent around day 14 in this model. Interestingly, expression of *Socs3*, an early response gene of IL-10 signaling, was also reduced on day 7. Finally, renal macrophage infiltration was assessed by immunohistochemical staining of F4/80 (**Fig. 6D**) and quantitative analysis (**Fig. 6E**). IL10-T-LNP-treated mice showed significantly fewer infiltrating macrophages in the renal cortex, further supporting the potent anti-inflammatory effects of targeted IL-10 delivery.

**Fig. 6.**
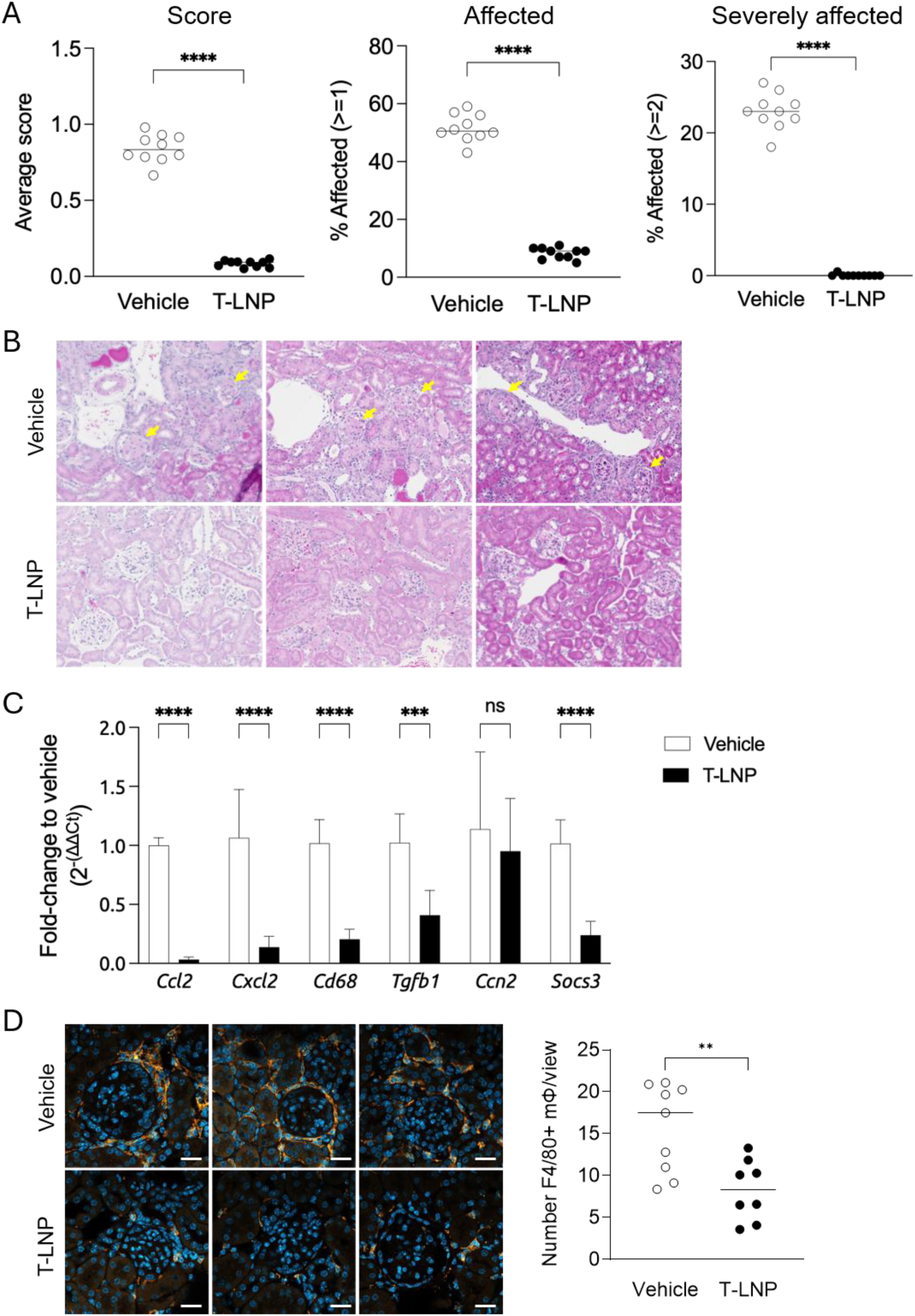
IL10-T-LNPs improve kidney histology in a mouse model for anti-GBM nephritis. (**A**) Quantification of affected glomeruli plotted as average score (left panel; scored as 0, normal; 1, <25% affected; 2: 26-50% affected; 3, 51-75% affected; and 4, >75% affected), or percentage of affected (middle) or severely affected (right) from total glomeruli (100-200 glomeruli/mouse counted, single dot per mouse and median depicted, n=10 per group; \*\*\*\**p*<0.00001). (**B**) Representative images of HE staining of kidneys from the anti-GBM mice, either. (**C**) Relative gene expression levels of indicated genes in kidney. *Rnap2* was used as a housekeeping gene (Error bars = SD, n=7 for vehicle and n=8 for T-LNP; \*\*\**p* < 0.001; \*\*\*\**p*<0.0001). (**D**) Representative images of immunofluorescent stainings of F4/80 in the kidney sections of vehicle and T-LNP treated groups (left panels) and quantification of F4/80-positive cells per view (10 views/mouse counted, single cells based on DAPI per mouse and median depicted, n=8 per group; \*\**p*<0.01). Scale bars, 20 µm.

To confirm the anti-inflammatory efficacy of IL10-T-LNPs in an alternative model of renal inflammation, mice were challenged with a sublethal dose of LPS, which induces local inflammation in multiple organs, including the kidneys (**Fig. S7A**). In accordance with the nephritis model, plasma IL-10 concentrations at both 24 and 48 hours were markedly increased following IL10-T-LNP administration (**Fig. S7B**). Treatment with IL10-T-LNPs significantly reduced urinary albumin excretion and BUN levels compared with vehicle-treated controls (**Fig. S7C,D**). Consistent with these functional improvements, renal mRNA expression of the inflammatory markers *Cxcl2*, *Cd68*, and *Socs3* was significantly reduced 24 hours after treatment.

Collectively, these findings demonstrate that IL10-T-LNPs effectively suppress renal inflammation, attenuate histological kidney damage, and preserve renal function across multiple mouse models of inflammatory glomerular kidney disease.

### 3.4. IL10-T-LNPs exhibit a favorable safety profile

We next evaluated the safety profile of IL10-T-LNPs in healthy mice. To this end, animals received intravenous injections of IL10-T-LNPs across a range of doses, after which cytokine responses at the mRNA and protein levels were assessed 4 hours post-administration, while liver and kidney function, general health parameters, and organ histology were evaluated at 24 and 48 hours (**Fig. 7A**). No significant or dose-dependent changes in body weight were observed compared with vehicle controls (**Fig. 7B**). Furthermore, IL10-T-LNP treatment did not affect general health status, including appearance, activity, or body condition (data not shown). Serum aspartate aminotransferase (AST) levels, used as an indicator of hepatic injury, remained comparable to those of untreated mice (**Fig. 7C**). Similarly, BUN levels and urinary albumin excretion were not significantly altered following IL10-T-LNP administration (**Fig. 7D,E**). To assess the potential induction of an mRNA-LNP-associated innate immune response, which has been reported to peak approximately 4 hours after administration [41], we quantified the expression of a panel of pro-inflammatory genes in renal tissue and measured circulating levels of multiple pro-inflammatory cytokines in serum. IL10-T-LNP treatment did not result in a significant induction of renal, liver or spleen mRNA expression of the pro-inflammatory mediators *Ccl2*, *Cxcl2*, *Il6*, *Tnfα*, or *Ip10* (**Fig. 7F, Fig. S8**). Consistent with these findings, serum IL-6 concentrations remained below the limit of detection in all treatment groups, while circulating MCP-1 levels were detectable but remained within the physiological range observed in healthy mice (data not shown). Furthermore, histological examination of kidney and liver, sections revealed no treatment-related abnormalities or pathological changes in IL10-T-LNP-treated mice compared with untreated controls (**Fig. 7G**).

**Fig. 7.**
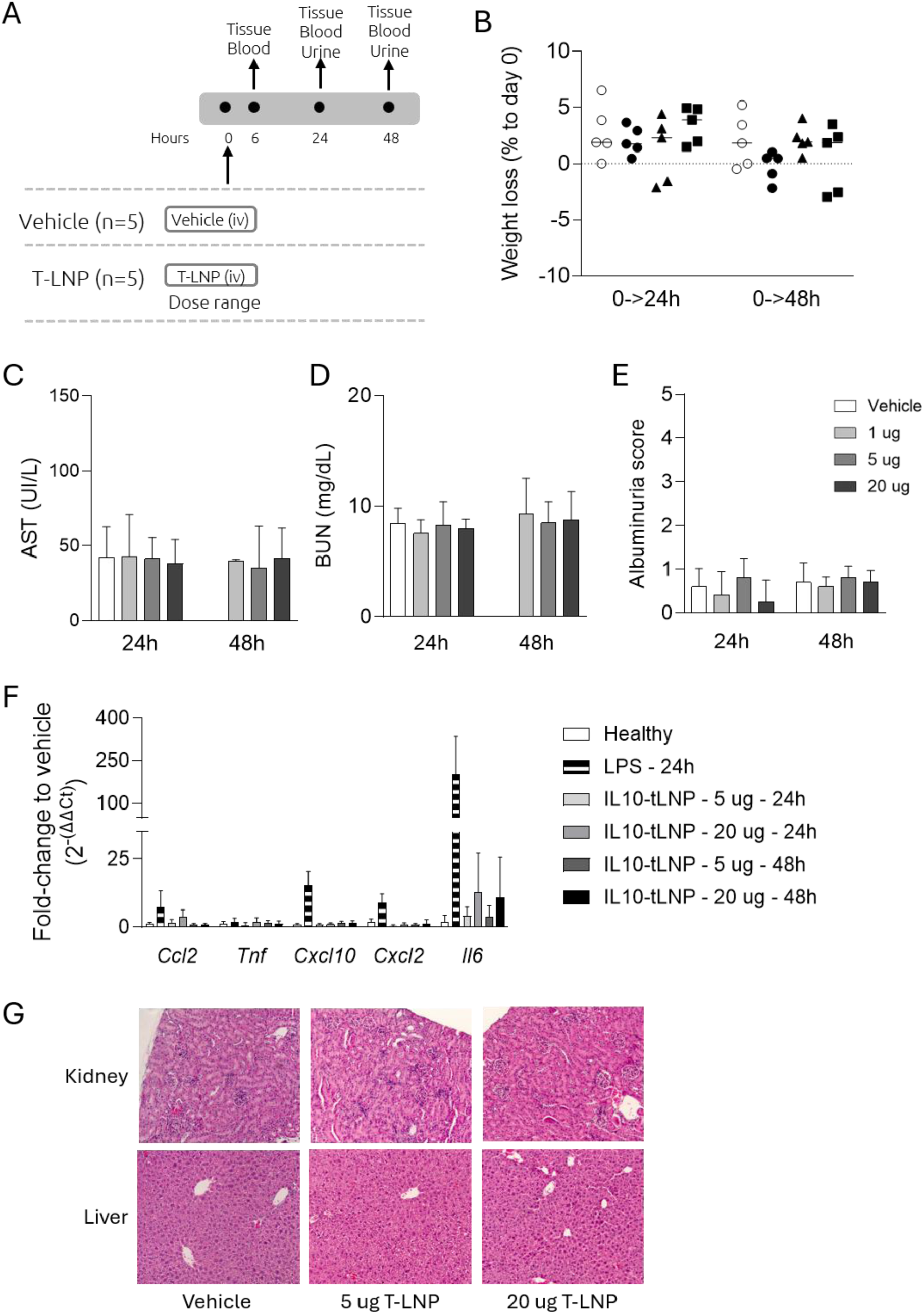
IL10-T-LNPs do not show toxicity upon single dose in mice. (**A**) Treatment scheme for wildtype mice; n=12 per group. (**B**) Weight loss compared to day 0, with single dots representing individual mice; open circles, vehicle; black circles 1 µg; black triangles 5 µg; black squares 20 µg. (**C-D**) Circulating AST (aspartate aminotransferase) (**C**) and blood urea nitrogen (BUN) (**D**) were measured in serum from mice treated with vehicle or indicated doses of T-LNPs. (**E**) Albumin score determined via Albustix on spot urine. (**F**) Relative gene expression levels of indicated genes in kidney. *Rnap2* was used as a housekeeping gene (Error bars = SD, n=5). (**G**) Representative images of HE staining from kidney and liver sections of mice treated for 48 hours with either vehicle or 20 µg T-LNP.

Collectively, these findings indicate that a single intravenous administration of IL10-T-LNPs, which is shown to induce a therapeutic effect in mouse models of glomerular inflammation, is well tolerated in mice and does not elicit detectable adverse effects on systemic inflammation, organ function, or tissue morphology.

## Discussion

In this study, we demonstrate that peptide-mediated targeting of IL-10 mRNA to the kidney can attenuate glomerular inflammation and improve disease outcomes, supporting its potential as a therapeutic strategy for renal inflammatory diseases [6][3–5][3,6,42]. Despite their diverse etiologies, many kidney diseases share glomerular inflammation as a key driver of progression. Inflammatory signals not only recruit and activate immune cells but also directly injure resident glomerular cells, suggesting that therapies targeting the glomerulus may provide benefits beyond those achieved by systemic immunosuppression alone [3,6,42]. Such strategies could improve local disease control while minimizing the adverse effects associated with chronic immunosuppressive therapy. The lactoferrin-derived peptide (hLF) described in this study provides a novel kidney targeting strategy that exhibits remarkably efficient uptake by glomerular endothelial cells. Although hLF was originally described as a cell-penetrating peptide (CPP) with characteristics similar to arginine-rich CPPs [33], its behavior in differentiated glomerular endothelial cells differed substantially from that of classical CPPs. Of note, both human and murine lactoferrin-derived peptides were efficiently internalized despite the minimal CPP activity of the murine peptide in HeLa cells (unpublished observations). Consistent with receptor-mediated uptake rather than the diverse uptake routes commonly used by CPPs, hLF uptake showed near-complete co-localization with transferrin, indicating predominant internalization through clathrin-mediated endocytosis [18]. Importantly, we identified ITLN-1, a glycosylphosphatidylinositol-anchored lectin previously implicated in lactoferrin binding [24], as a key mediator of this selective uptake. ITLN-1 was expressed in differentiated glomerular endothelial cells and in mouse glomeruli, and its expression increased following TNFα stimulation. This observation is in agreement with previous reports demonstrating upregulation of ITLN-1 in activated epithelial and immune cells [25–27]. Furthermore, ITLN-1 strongly co-localized with transferrin-positive endocytic vesicles, was pulled down from cell lysates through hLF, and knockdown of ITLN-1 markedly reduced uptake of both hLF and mLF. Together, these results provide direct evidence that ITLN-1 facilitates the internalization of lactoferrin-derived peptides. Binding of hLF to both human and mouse ITLN-1 supports the translational applicability of this targeting strategy.

Our findings are consistent with the broader biological functions of ITLN1. In enterocytes, ITLN-1 mediates clathrin-dependent endocytosis of lactoferrin and contributes to iron uptake [20,28,29], while in airway epithelium it promotes microbial clearance through recognition of pathogen-associated glycans [26,30,31]. In addition, under its alternative designation omentin-1, ITLN-1 has been implicated in metabolic regulation and insulin sensitivity [32,33]. The demonstration of ITLN-1 expression in glomerular cell populations extends the known tissue distribution of ITLN-1 beyond the organs reported in previous studies [20,26,34–37].

Importantly, hLF can be exploited for active kidney targeting of mRNA-LNPs. First, a modified LNP formulation with altered lipid composition (DeLiver LNPs) was shown to reduce uptake by the liver and spleen while preserving key physicochemical properties, including particle size, encapsulation efficiency, and stability. Second, hLF-conjugated LNPs (T-LNPs) displayed significantly enhanced uptake by glomerular endothelial cells in both dose-dependent and time-dependent manners. This uptake translated into efficient intracellular delivery of mRNA and robust expression of both a reporter protein (secreted luciferase) and the therapeutic cytokine IL-10. Targeted mRNA delivery to glomerular cells is of particular interest because the glomerulus plays a critical role in renal filtration and represents a primary site of injury in immune-mediated and proteinuric kidney diseases. To date, no clinically approved technology enables efficient and selective delivery of nucleic acid therapeutics to glomerular endothelial cells.

Consistent with receptor-mediated targeting, T-LNPs exhibited enhanced activity in inflamed kidneys following LPS-induced inflammation, a condition associated with increased ITLN-1 expression. Within the kidney, T-LNPs localized broadly throughout glomeruli, suggesting delivery to endothelial cells and podocytes and resulted in clinically relevant protein levels. Achieving therapeutically relevant nucleic acid delivery to the kidney is particularly significant because renal accumulation of conventional LNPs is typically limited by dominant hepatic uptake, a major barrier to the development of RNA-based treatments for kidney diseases.

Therapeutically, IL10-T-LNPs produced marked improvements in renal function in the anti-GBM nephritis model, as evidenced by reductions in BUN, serum creatinine, and proteinuria, together with improvements in GFR. Notably, treatment effects became apparent within one day of administration and were sustained throughout the 7-day observation period. Several functional parameters returned to levels approaching pre-disease baseline values, indicating substantial restoration of renal function. Furthermore, treatment significantly reduced the expression of pro-inflammatory genes, urinary MCP-1 concentrations, and macrophage infiltration within the kidney, demonstrating potent suppression of renal inflammation. Histological analyses further revealed reduced glomerular damage. Given that the anti-GBM model closely recapitulates key features of human crescentic glomerulonephritis, including rapid inflammatory injury and progressive loss of renal function [26,42], efficacy in this stringent model provides strong evidence that targeted IL-10 mRNA therapy can counteract both inflammatory and functional deterioration in severe immune-mediated kidney disease.

Interestingly, IL10-T-LNP treatment reduced Socs3 expression, suggesting attenuation of inflammatory cytokine signaling. While SOCS3 acts as a negative feedback regulator of cytokine responses, sustained SOCS3 expression may also restrain IL-10/STAT3-mediated anti-inflammatory signaling. Thus, reduced Socs3 expression may reflect both a lower inflammatory burden and a more favorable environment for IL-10-driven immune regulation, further supporting the immunomodulatory activity of IL10-T-LNPs in the diseased kidney.

In addition, IL10-T-LNPs attenuated renal injury in the LPS-induced kidney inflammation model, as demonstrated by reduced BUN levels and decreased albuminuria. Treatment also suppressed renal inflammatory responses, reflected by reduced expression of multiple pro-inflammatory cytokines. Because the LPS model isolates inflammation-driven mechanisms of renal injury without inducing fulminant sepsis, it provides a valuable platform for evaluating immunomodulatory therapies during the early phases of acute kidney injury. The efficacy observed in this model further supports the broad anti-inflammatory potential of targeted IL-10 mRNA delivery in renal disease.

Importantly, IL10-T-LNPs demonstrated a favorable safety and tolerability profile following systemic administration. Treatment did not result in detectable signs of acute toxicity, as evidenced by unchanged body weight, general health status, liver and kidney function parameters, and tissue morphology. Moreover, IL10-T-LNP administration did not induce pro-inflammatory cytokine or chemokine responses at either the mRNA or protein level, indicating minimal innate immune activation under the conditions tested. This finding is particularly relevant given that inflammatory responses have been identified as a potential limitation of mRNA-LNP therapeutics [43]. Notably, IL10-T-LNP treatment also did not exacerbate inflammatory responses in either the LPS or anti-GBM models, in contrast to observations reported for other LNP formulations [44]. Together, these findings demonstrate that kidney-targeted delivery of IL-10 mRNA can be achieved without detectable adverse effects on systemic inflammation or organ function, supporting the translational potential of IL10-T-LNPs as a safe therapeutic strategy for glomerular inflammatory diseases.

Taken together, these findings establish ITLN-1-mediated targeting of glomerular cells as a promising strategy for renal mRNA delivery and provide compelling evidence that targeted IL-10 mRNA therapy can effectively suppress inflammation, preserve glomerular integrity, and restore kidney function in inflammatory kidney diseases. Beyond IL-10, this platform may enable the selective delivery of a broad range of therapeutic nucleic acids to the glomerulus, opening new opportunities for the treatment of immune-mediated and proteinuric renal disorders.

## CRediT authorship contribution

AH.vA: Conceptualization, Formal analysis, Investigation, Methodology, Writing – review & editing; F.B.: Investigation, Methodology; R.E.: Investigation, Methodology; L.H.: Investigation, Methodology; J.vA-vdW.: Conceptualization, Formal analysis, Funding acquisition, Supervision, Visualization, Writing – original draft; J.vdV.: Funding acquisition, Supervision, Writing – review & editing; R.B.: Conceptualization, Funding acquisition, Supervision, Writing – review & editing; J.D.: Conceptualization, Formal analysis, Funding acquisition, Investigation, Methodology, Supervision, Writing – original draft.

## Declaration of competing interest

J.D., AH.vA, J.vA-vdW, and R.B. are co-founders of Mercurna B.V., which develops mRNA therapeutics. J.D., AH.vA, and R.B. are co-founders of RIBOPRO B.V., which offers mRNA-LNP technology services.

## Acknowledgements

This work was supported by Innovation Grants from the Dutch Kidney Foundation (IP12.93, 14IOP14, and 16OI22). We thank the Electron Microscopy Center of Radboudumc for excellent technical support with Cryo-TEM measurements.

