## Supplemental data for "Targeted IL-10 mRNA Therapeutics for the Treatment of Glomerular Inflammatory Diseases"

### Appendix A. Supplementary data

**Fig. S1.** Intelectin-1 (ITLN-1) is expressed in mGEnC and involved in the uptake of lactoferrin-derived peptides. (**A**) Cells were incubated with 5 µM of the indicated peptides for 24 hours and cell viability was determined using the resazurin assay (error bars = SEM, n=3). (**B**) mGEnC were co-incubated with 5 µM fluorescein-labeled hLF and Alexa Fluor 633-labeled transferrin, incubated for 10 minutes, washed and analyzed by confocal microscopy. Scale bars, 30 µm. (**C**) mGEnC incubated with 5 µM hLF in combination with 100 µg/mL Alexa Fluor 633-labeled transferrin (Tf) were fixed and permeabilized and stained for ITLN-1. Co-localization of transferrin and ITLN-1 was visualized with confocal microscopy. Scale bars, 30 µm. (**D**) Immunoblot of the peptide pull down assay of hLF-v5 with human ITLN-1 expressing HeLa cells, where binding competition was established through increasing concentrations of hLF. The binding was analyzed with anti-HA antibody for detection of ITLN1.

**Fig. S2.** hLF distributes to kidney in an LPS-induced inflammation mouse model. (**A**) Analysis of extracted organs after intravenous injection of Cy5.5-hLF in mice treated with LPS (left) or untreated (right).

**Fig. S3.** Optimized LNPs achieve reduced off-targeting in liver and enhanced expression in kidneys. (**A**) Firefly luciferase (Fluc) activity in liver and kidneys of mice injected with 5 µg (0.25 mg mRNA/kg) of either the classical or optimized LNP formulation, encapsulating Fluc mRNA. Mice were imaged at the indicated timepoints. (**B**) Luciferase activity in kidneys of healthy and LPS-treated mice injected with either vehicle of 5 µg (0.25 mg mRNA/kg) of T-LNPs containing nanoluciferase mRNA. Bioluminescence was measured in complete organs.

**Fig. S4.** Stability, activity and cellular uptake of targeted LNPs. (**A**) Silver-stained protein gel showing conjugation of the targeting peptide to DSPE-PEG-azide lipid. (**B**) Stability of LNP formulations with (black circles) and without (open circles) conjugation of hLF-v5 was determined by measuring the size weekly over a period of 4 weeks. (**C**) Activity of the non-targeted (open circles) and targeted (black circles) LNPs, encapsulating secreted nanoluciferase mRNA, was determined by measuring luciferase activity at 24 hours after addition to hGEnC. Conjugation was performed fresh each week, for a period of 4 weeks. (**D**) Confocal images of hGEnC after incubation with targeted LNPs (T-LNPs) incorporating AF647-labeled mRNA (green; middle panel) compared to transfection of AF647-labeled mRNA using LipoFectamine MessengerMax, both at 1 µg mRNA/ml and 24 hours incubation. Nuclei were stained with DAPI (blue; top panel). Bottom panel shows merged images. Scale bars, 30 µm.

**Fig. S5.** IL10-T-LNPs are equally effective as dexamethasone in improving renal function in a mouse model for anti-GBM nephritis. (**A**) Treatment scheme for anti-GBM mouse model. NTS, nephrotoxic serum; FCA, Freund's complete adjuvant; n=6 per group. (**B**) Urinary albumin/creatinine ratio (uACR) was determined in 24-hour urine at day 0, 3 and 10. (**C-D**) Circulating blood urea nitrogen (BUN) (C), and serum creatinine (D) were measured in serum from mice treated with vehicle or IL-10 T-LNPs. (**E**) GFR was measured in multiple mice on day 1, 3 and 10.

**Fig. S6.** IL10-T-LNPs improve kidney histology in a mouse model for anti-GBM nephritis. (**A**) Representative images of PAS staining of kidneys from the anti-GBM mice, either vehicle or T-LNP treated.

**Fig. S7.** IL10-T-LNPs improve inflammation and renal function in LPS-induced nephritis in mice. (**A**) Treatment scheme for LPS-induced inflammation in mice (n=8). (**B**) Circulating IL-10 protein levels were determined in plasma of vehicle and IL10-T-LNP-treated mice at 24 and 48 hours. (**C**) Albuminuria score was determined based on Albustix readings at 24 and 48 hours after LPS injection (error bars = SD; $****p < 0.0001$). (**D**) Blood urea nitrogen (BUN) was measured in plasma at 24 and 48 hours (error bars = SD; $*p < 0.05$). (**E**) Relative gene expression levels of indicated genes in the kidney at 24 hours. *Rnap2* was used as a housekeeping gene (Error bars = SD, n=3 for vehicle and n=8 for T-LNP; $*p < 0.05$; $***p < 0.001$; $****p < 0.0001$).

**Fig. S8.** IL10-T-LNPs do not show immunogenicity in liver or spleen. (**A**) Relative gene expression levels of indicated genes in liver. *Rnap2* was used as a housekeeping gene (Error bars = SD, n=5). (B) Relative gene expression levels of indicated genes in spleen. *Rnap2* was used as a housekeeping gene (Error bars = SD, n=5).

### Supplemental Figure 1

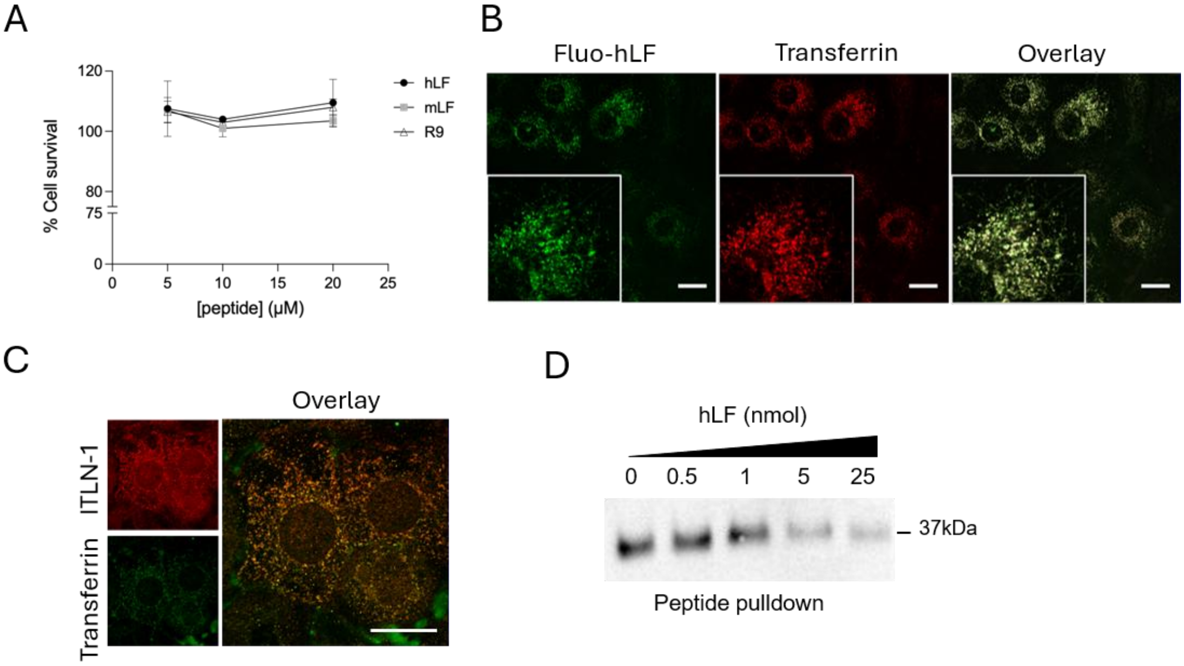

### Supplemental Figure 2

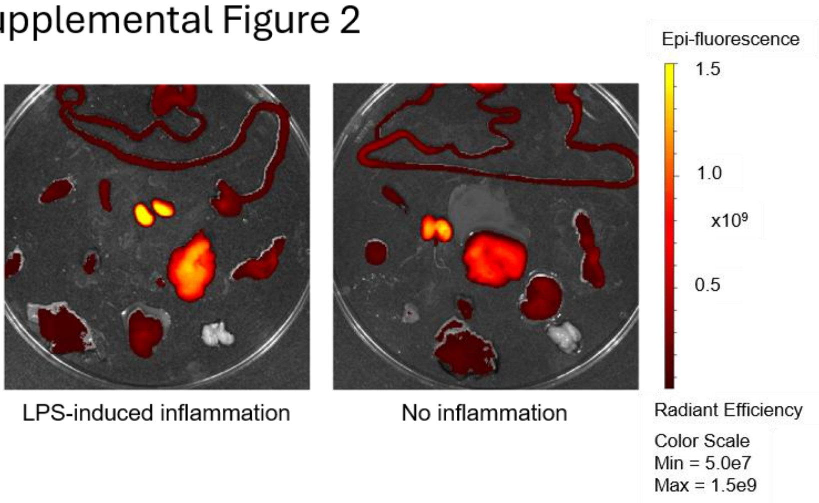

### Supplemental Figure 3

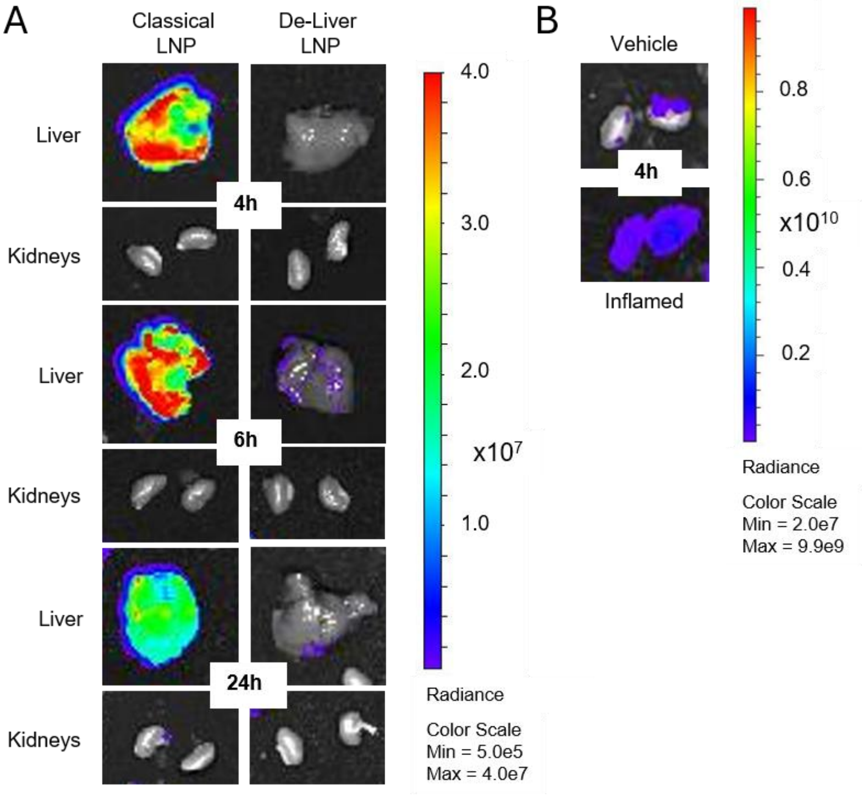

### Supplemental Figure 4

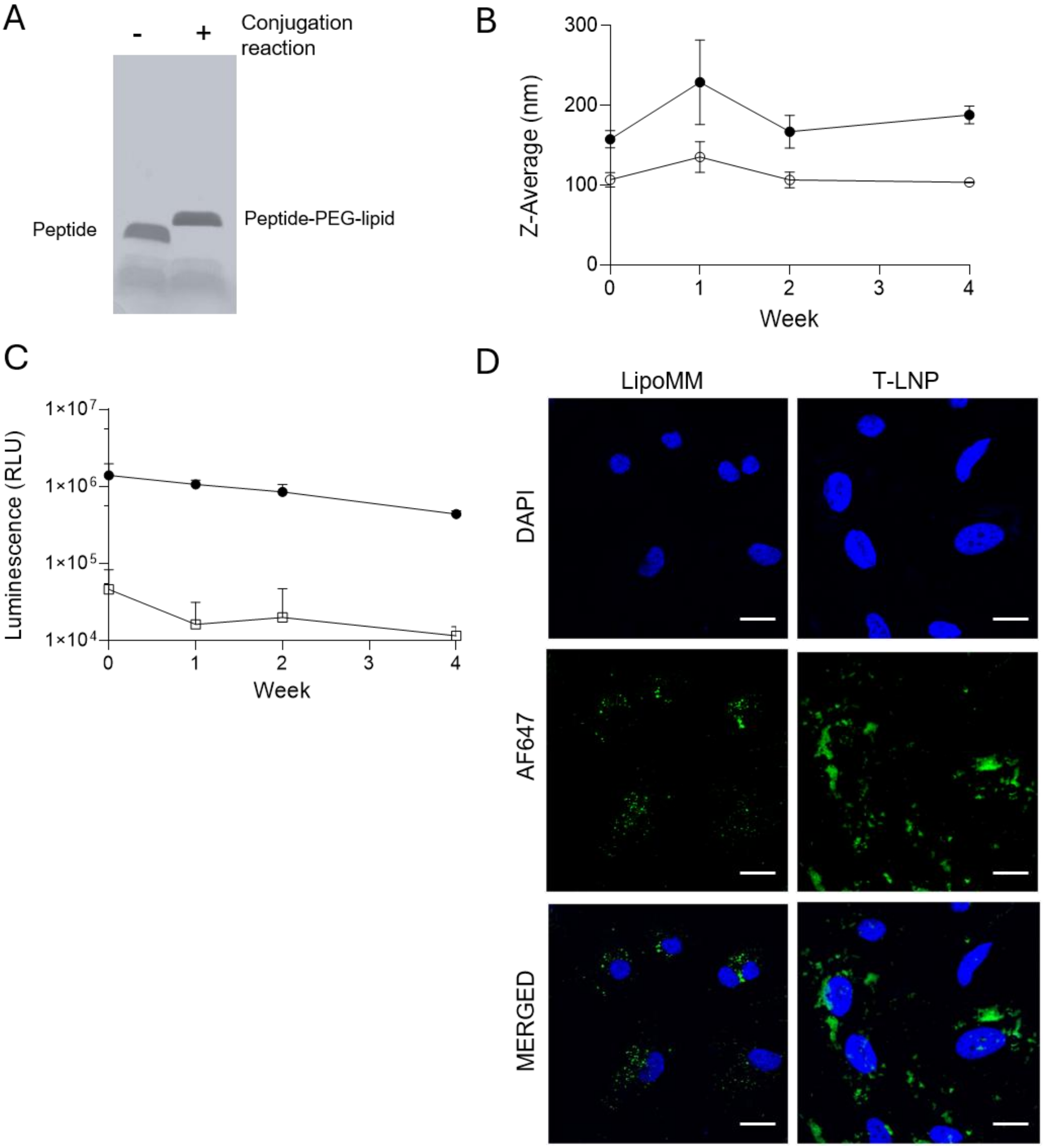

### Supplemental Figure 5

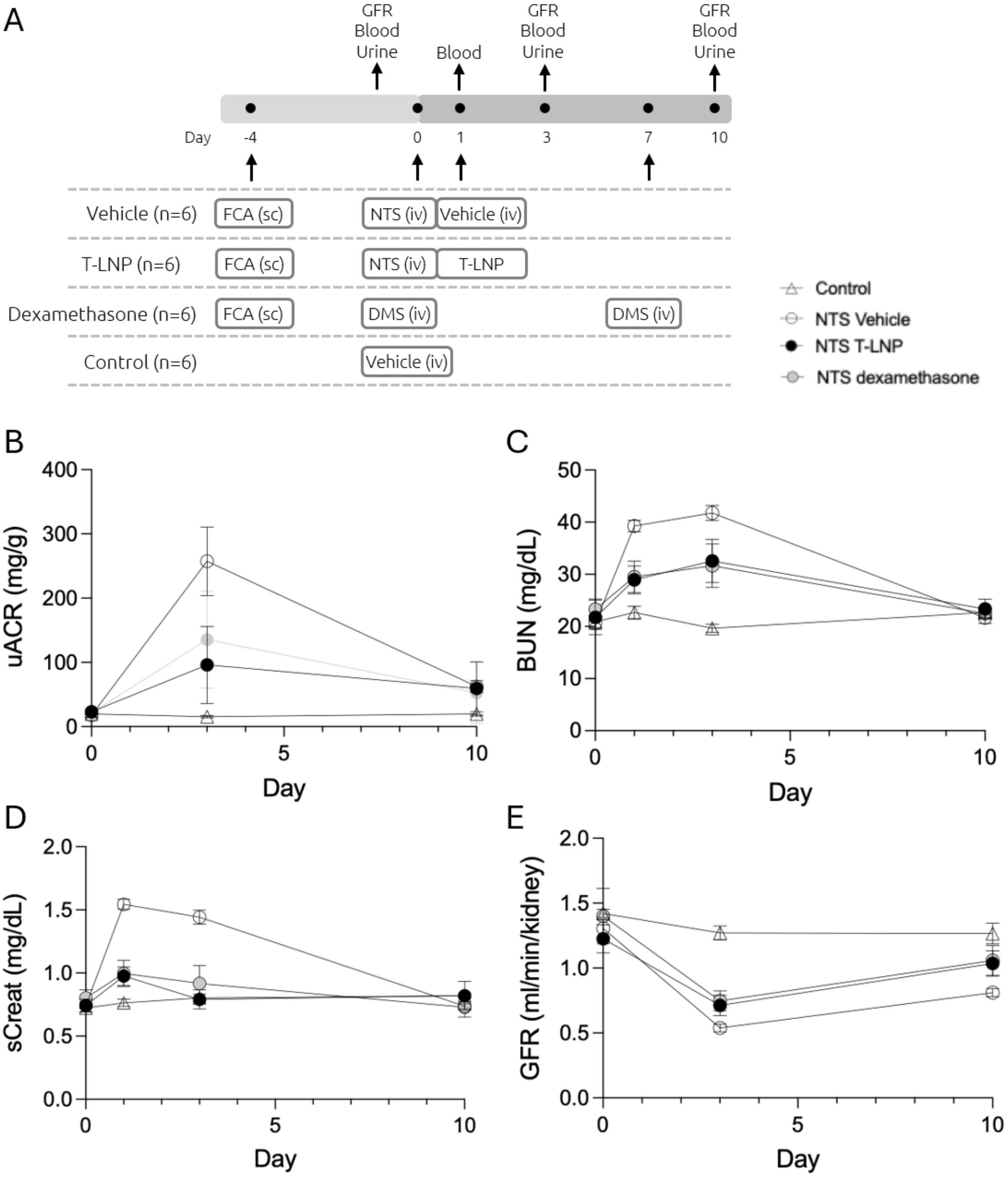

### Supplemental Figure 6

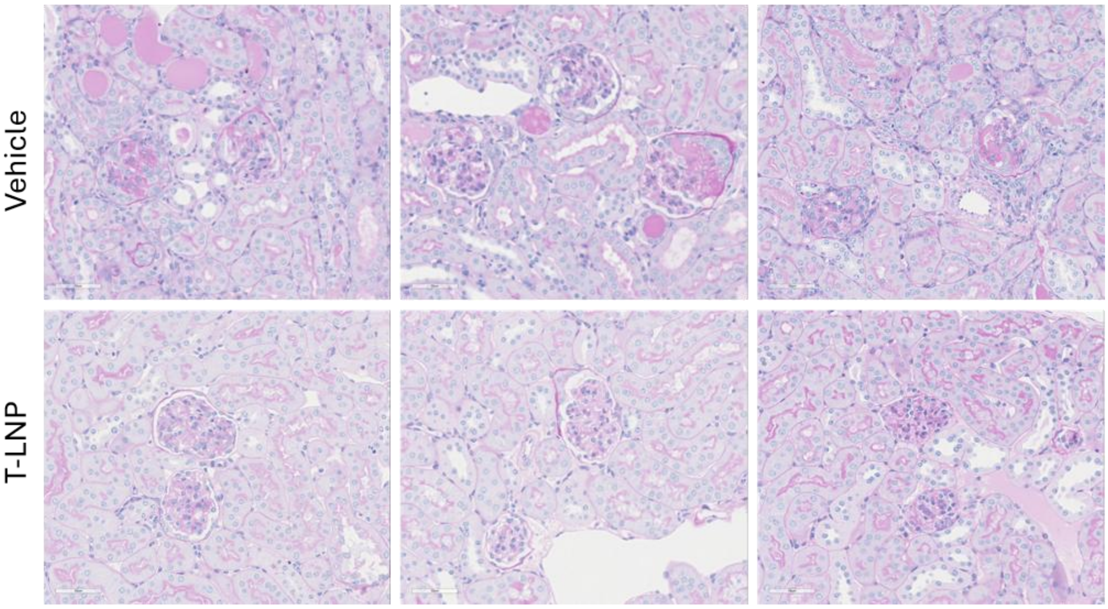

### Supplemental Figure 7

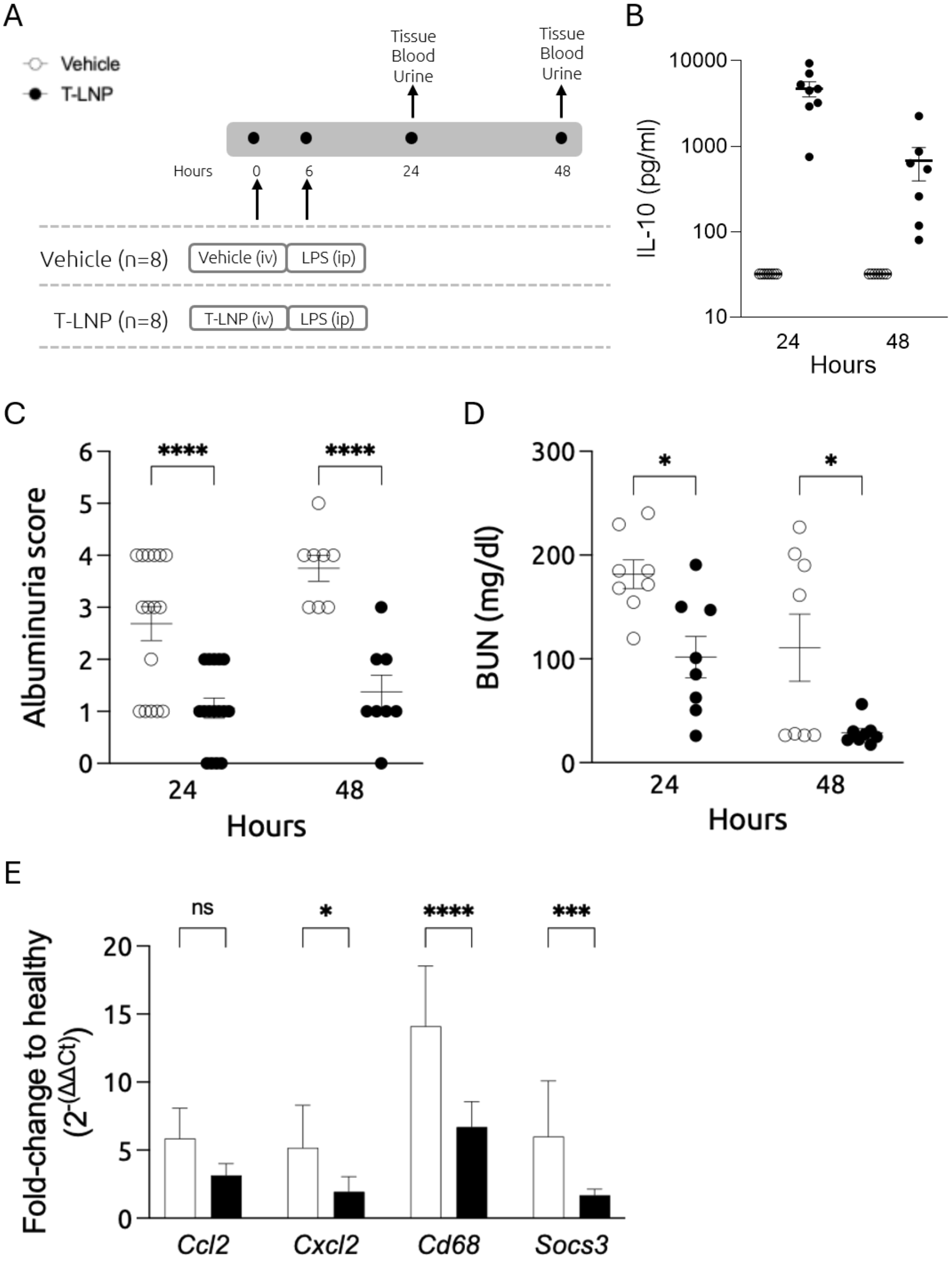

### Supplemental Figure 8

A

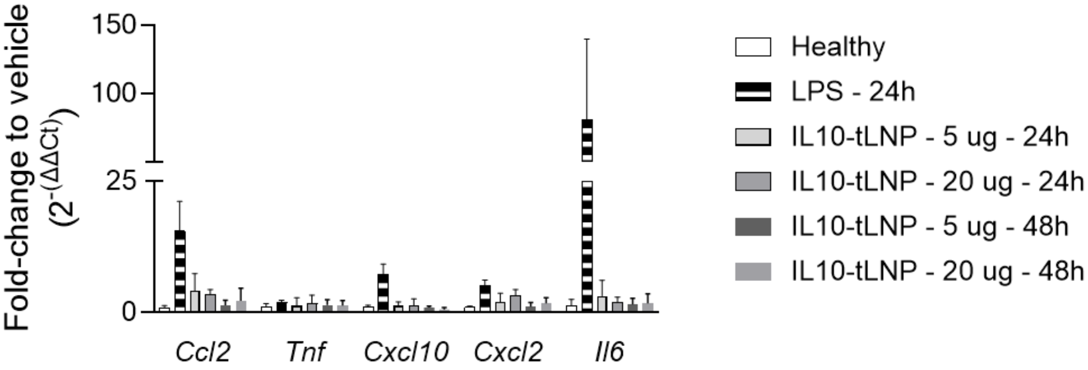



B

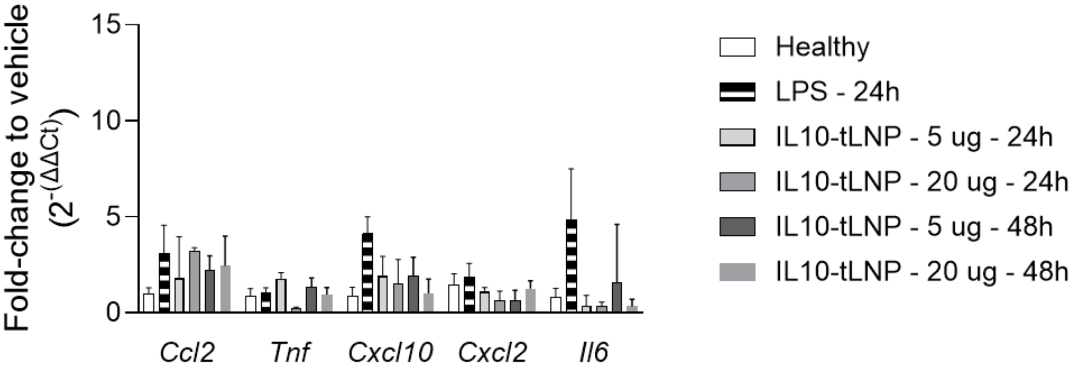
